# ηθDNA: A Coarse-Grained Model for Simulating Canonical and Noncanonical DNA Compatible with the SIRAH Force Field

**DOI:** 10.64898/2026.12.11.773464

**Authors:** Gabriela da Rosa, Leandro Grille, Adrián E. Roitberg, Pablo D. Dans

## Abstract

The last two decades of coarse-grained (CG) modeling have taken DNA simulations to the microsecond and mesoscale regimes. Unfortunately, most CG models were built around the B-form duplex, and cannot hold the backbone and base orientations found in Z-DNA, G-quadruplexes, junctions, or protein-bound DNA. We present here ηθDNA, a CG model with seven or eight beads per nucleotide that keeps the Watson–Crick, Hoogsteen, and sugar edges of the bases, and runs in AMBER together with the SIRAH force field for water, ions, and proteins. Backbone and glycosidic conformations are governed by two per-base correction maps (CMAPs) acting on the pseudotorsion pairs η/θ and φ/χ, each obtained as the difference between a target mined from 3,862 crystal structures and the free-energy surface of the uncorrected model (computed by two-dimensional umbrella sampling). Over 111 μs of simulation of 24 systems, we found that the model stays within 1.7–4.4 Å of the experimental structures of B-, A-, and Z-DNA, a hairpin, Holliday junctions, an aptamer, parallel and antiparallel G-quadruplexes with their channel cations, a nucleosome, and a RuvA–junction complex, running at 4–13 μs/day on a single GPU. Under the same protocol, the native SIRAH DNA model is closer to experiment for B-DNA, but loses the base pairs of Z-DNA (9% vs 66% formed) and of a protein-bound junction (34% vs 52%). A system builder, a template-based backmapping tool for noncanonical conformations, and a browser application make the model directly usable with AMBER.

## 1. INTRODUCTION

Molecular dynamics (MD) simulations have become an established tool to study the structure, the sequence-dependent flexibility, and the recognition of DNA.^1,2^ After three decades of continuous refinement, from the second-generation AMBER force field of Cornell and coworkers^3^ through parmbsc0,^4^ parmbsc1,^5^ and the OL family,^6–8^ the latest-generation force fields produce atomistic B-DNA ensembles in close agreement with experiment.^9^ Community efforts such as the Ascona B-DNA Consortium have used them to map the sequence-dependent behavior of the double helix in the microsecond range.^10,11^ However, the computational cost of atomistic MD limits its reach, and chromatin fibers, protein–DNA assemblies, and slow conformational processes involve length and time scales that remain prohibitive.

In this context, coarse-grained (CG) models address this gap by grouping atoms into effective interaction sites, with interactions parameterized from experimental targets (top-down), from atomistic reference data (bottom-up), or from a combination of both.^12–15^ Residue-level CG models are generally expected to run at least two orders of magnitude faster than state-of-the-art atomistic simulations.^15^ The models proposed over the last two decades span a very wide range of resolutions. With one or two sites per nucleotide, the models of Savelyev and Papoian,^16^ Naômé et al.,^17^ Maffeo et al.,^18^ Kapoor et al.,^19^ and CGeNArate^20^ reach mesoscopic sizes and, in the last case, kilobase-long duplexes. Helical and rigid-base descriptions, such as the model of Gonzalez et al.,^21^ the pentamer-level model of López-Güell et al.,^22^ and MC-eNN,^23^ capture the sequence-dependent and multimodal elasticity of the duplex and can be mapped back to atomistic detail. oxDNA treats each nucleotide as a rigid body with anisotropic stacking and pairing and reproduces duplex thermodynamics and mechanics.^24,25^ Three-site-per-nucleotide models, namely the 3SPN family,^26–28^ its implementation in CafeMol,^29^ TIS-DNA,^30^ and MADna,^31^ distinguish phosphate, sugar, and base and describe hybridization, melting, and elasticity. Notably, the variant of Linak et al. added Hoogsteen pairing to reach G-quartets, i-motifs, and triplexes.^32^ At higher resolution, the physics-based model of Maciejczyk et al.,^33^ the Martini extension to DNA,^34^ and SIRAH^35^ keep enough chemical detail to describe grooves and specific base pairing.

SIRAH represents each nucleotide with six beads placed on atomic positions: three for the backbone (P, C5′, and C1′) and three on the Watson–Crick edge of the base, each carrying a partial charge, so that base pairing arises from electrostatics and the Hamiltonian is that of an atomistic force field.^35^ First developed in implicit solvent, it was later combined with the WT4 explicit CG water and CG ions,^36^ used to study DNA breathing and bending over multimicrosecond trajectories,^37^ and integrated into a force field that also covers proteins, with specific corrections for protein–DNA interfaces that allowed simulations of nucleosomes and oligonucleosome arrays.^38–40^

Unfortunately, despite this diversity, a common limitation persists. As a recent review points out, most CG models were primarily devised to describe the B form of DNA, and their capacity to reproduce other conformations remains to be explored. In fact, CG representations have historically had problems with noncanonical base pairing.^15^ The limitation is often built into the design (backbone terms centered on B-form geometry, a single pairing edge, elastic networks, or a helical reference frame). The original SIRAH paper already stated that Hoogsteen and sugar-edge pairs were out of reach of the model, and that the A→B transition it displayed could be a consequence of a parameterization aimed at B-DNA.^35^ Yet, far from being a uniform and rigid double helix, DNA is a structurally polymorphic molecule. Left-handed Z-DNA,^41^ G-quadruplexes,^42^ and four-way junctions^43^ involve *syn* nucleotides, Hoogsteen pairs, and backbone conformations far from those of the B helix, and DNA bound to proteins is frequently distorted away from canonical values.^44^ Is it then possible to describe all these conformations, together with the canonical duplex, with a single CG model?

Capturing this diversity requires a description of the backbone that is not tied to the B helix. At the atomistic level, the backbone conformation is defined by six torsions (α, β, γ, δ, ε, and ζ, Figure 2A), which span a multidimensional space that is difficult to characterize and to reproduce in a reduced model. A compact way of describing these backbone conformations is the pair of pseudotorsions η (C4′_i−1_–P_i_–C4′_i_–P_i+1_) and θ (P_i_–C4′_i_–P_i+1_–C4′_i+1_), first introduced by Olson,^45^ and later turned by Pyle’s group into a Ramachandran-like representation of RNA structure.^46,47^ The same P–C4′ trace is the backbone of the CG representations used for RNA structure prediction.^48^ We recently revisited this space for RNA^49^ and extended it to DNA,^44^ analyzing 51,665 trinucleotides from 3,862 crystal structures of “naked” and protein-bound DNA solved at 2.5 Å resolution or better.

Despite involving only two variables, the η–θ map discriminates the main structural families of DNA. Besides the dominant helical region, which contains 85% of the trinucleotides, it shows ten high-density (sub)regions populated by specific motifs: Z-DNA (regions Ia and IV), A-DNA (Ic), G-quadruplexes (Ib, Va, and Vb), Holliday junctions (Vc), and backbone states induced by proteins (II, III, and VI). Very interestingly, the map is sensitive enough to separate the two nucleotide types of Z-DNA. Region Ia is dominated by *syn* guanines with mostly North sugars (88% *syn*), whereas region IV contains *anti* cytosines with South sugars (99% *anti*), which shows that the glycosidic orientation and the sugar pucker leave a clear footprint on the backbone. Note that the energy differences estimated from the populations of these regions are small, most of them below 2 *k*_B_*T* between noncanonical states.

These properties make η and θ a natural choice for the backbone of a CG model. If P and C4′ are retained as interaction sites, η and θ become the torsional degrees of freedom of the CG backbone itself, so the conformational landscape observed in experimental structures can be used directly as a parameterization target, without reconstructing the six atomistic torsions. We proposed this strategy in our previous work,^44^ and in this contribution, we present ηθDNA, a CG model built on that idea. Each nucleotide has seven or eight beads placed on atomic positions: P, C4′, the glycosidic nitrogen, and four or five base atoms that sample the Watson–Crick, Hoogsteen, and sugar edges (Figure 1). The model uses the AMBER Hamiltonian and the SIRAH WT4 water, ions, and proteins. Its distinctive elements are two per-base correction maps (CMAPs)^50,51^ that replace the one-dimensional torsions of the backbone and of the glycosidic bond: one over η/θ, fitted to the experimental map, and one over a second pair of consecutive pseudotorsions, φ/χ, which couples the orientation of the base to the backbone (Figure 2). In a first step, we describe the parameterization of the model. In a second step, we benchmark it on 24 systems (111 μs in total) that cover B-, A-, and Z-DNA, a hairpin, junctions, an aptamer, G-quadruplexes, a minicircle, and two nucleoprotein complexes, and we compare it directly with the native SIRAH DNA model under the same protocol. Finally, we describe the tools distributed with the model (a system builder, a backmapping procedure with templates for noncanonical nucleotides, and a web application that runs both in the browser). Overall, we present here a CG model able to simulate canonical and noncanonical DNA within the same force field.

**Figure 1.**
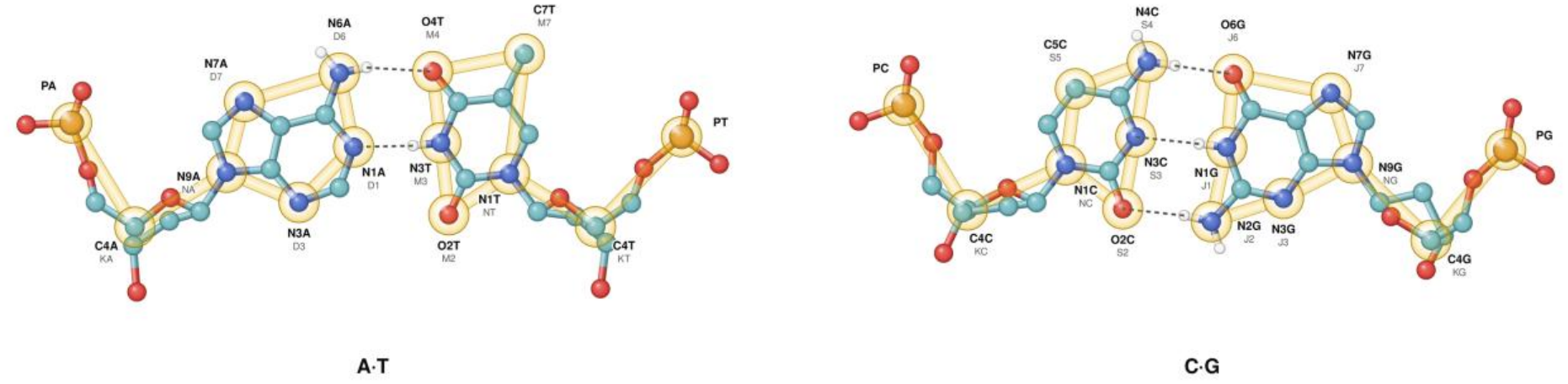
Coarse-grained mapping of ηθDNA, shown on the A·T (DAX·DTX) and C·G (DCX·DGX) Watson–Crick pairs of the Drew–Dickerson dodecamer (PDB 1BNA). The atomistic structure is drawn as balls and sticks (only polar hydrogens) with the Watson–Crick hydrogen bonds as dashed lines; the CG beads and their bonds are the translucent yellow spheres and rods. Each bead is labeled with its name (bold) and its atom type. View from the 5′ end of the left strand, major groove at the top.

## 2. METHODS

### 2.1. Coarse-Grained Mapping

Each nucleotide is mapped onto seven (A, C, T) or eight (G) beads, all placed at the position of a heavy atom of the atomistic structure (Figure 1, Table 1). The backbone has two beads (on P and C4′), and a third bead on the glycosidic nitrogen (N9 in purines, N1 in pyrimidines) links it to the base. Since P and C4′ are retained, η and θ are computed on the CG trajectory exactly as on an atomistic structure. The base is described by four beads (five in guanine) chosen to keep its three interaction edges: N1 and N6 (A), N1, N2, and O6 (G), N3, N4, and O2 (C), and N3, O4, and O2 (T) on the Watson–Crick edge; N7 with N6 or O6 on the Hoogsteen edge of purines; and N3 (purines) or O2 (pyrimidines) on the sugar edge. The C5 atom of cytosine and the methyl carbon of thymine mark the major-groove side of pyrimidines. With these beads the base is a planar ring whose orientation with respect to the backbone, *anti* or *syn*, is defined. The 5′-terminal nucleotide has no phosphate bead. In the topology, internal nucleotides are the residues DAX, DGX, DCX, and DTX, and terminal nucleotides have their own residues: AX5, GX5, CX5, and TX5 at the 5′ end and AX3, GX3, CX3, and TX3 at the 3′ end.

**Table 1.** Beads of the ηθDNA Model*^a^*.

| **Nucleotide** | **Bead name (atom)** | **Type** | **Charge (*e*)** | ***R*<sub>min</sub>/2 (Å)** | **ε (kcal/mol)** | **Edge or role** |
|---|---|---|---|---|---|---|
| all | P*x* (P) | P*x* | −1.0 | 3.100 | 0.300 | phosphate |
|  | C4*x* (C4′) | K*x* | 0 | 2.900 | 0.400 | sugar |
|  | N9A, N9G, N1C, N1T | N*x* | 0 | 1.955 | 0.400 | glycosidic N9/N1 |
| adenine | N7A (N7) | D7 | −0.2 | 1.700 | 0.450 | Hoogsteen |
|  | N6A (N6) | D6 | +0.2 | 1.700 | 0.400 | WC, Hoogsteen |
|  | N1A (N1) | D1 | −0.2 | 1.700 | 0.450 | WC |
|  | N3A (N3) | D3 | +0.2 | 1.700 | 0.400 | sugar edge |
| guanine | N7G (N7) | J7 | −0.2 | 1.700 | 0.450 | Hoogsteen |
|  | O6G (O6) | J6 | −0.2 | 1.530 | 0.700 | WC, Hoogsteen |
|  | N1G (N1) | J1 | +0.3 | 1.700 | 0.350 | WC |
|  | N2G (N2) | J2 | +0.3 | 1.700 | 0.350 | WC, sugar edge |
|  | N3G (N3) | J3 | −0.2 | 1.700 | 0.450 | sugar edge |
| cytosine | C5C (C5) | S5 | 0 | 1.498 | 0.109 | major-groove side |
|  | N4C (N4) | S4 | +0.4 | 1.700 | 0.250 | WC |
|  | N3C (N3) | S3 | −0.2 | 1.700 | 0.450 | WC |
|  | O2C (O2) | S2 | −0.2 | 1.530 | 0.500 | WC, sugar edge |
| thymine | C7T (C7, methyl) | M7 | 0 | 1.498 | 0.109 | major-groove side |
|  | O4T (O4) | M4 | −0.2 | 1.530 | 0.500 | WC, Hoogsteen |
|  | N3T (N3) | M3 | +0.4 | 1.700 | 0.250 | WC |
|  | O2T (O2) | M2 | −0.2 | 1.530 | 0.500 | sugar edge |

<sup>*a*</sup>Every bead has a mass of 280 amu. *x* = A, C, G, or T: the backbone bead names and types are base-specific but share their nonbonded parameters. Bead names are those of the topology and coordinate files. *R*<sub>min</sub>/2 and ε are the Lennard-Jones parameters in AMBER convention; the pairs with specific well depths are listed in Section 2.6. WC: Watson–Crick.

The phosphate bead carries a charge of −1 *e*. As in SIRAH,^35^ the beads on hydrogen-bond donors and acceptors carry partial charges of ±0.2 to ±0.4 *e* that add up to zero within each base, so that base pairing has an electrostatic component. All beads have the same mass (280 amu). Note that redistributing the mass does not alter thermodynamic properties, and allows us to use a time step of 20 fs.

### 2.2. Potential Energy

The potential energy of ηθDNA (eq 1) is the sum of the bonded terms for bonds, angles, and proper and improper torsions (eq 2), two correction maps (CMAP terms) acting on pairs of consecutive pseudotorsions, η/θ and φ/χ (eq 3), and the nonbonded Lennard-Jones and Coulomb terms (eq 4). All of these are standard energy terms of the AMBER force fields, including the CMAP term originally developed for protein backbones,^52^ so the model runs in AMBER without code modifications:

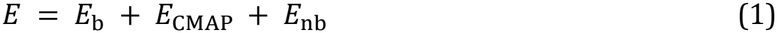

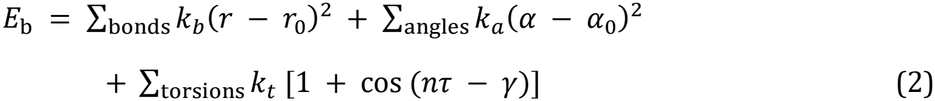

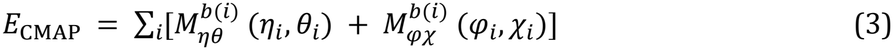

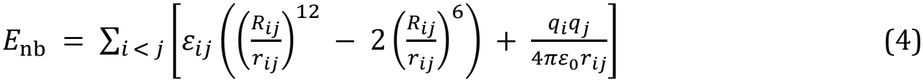

In eq 2, bonds and angles are harmonic, and torsions are cosine terms of periodicity *n* and phase γ. All bonds share a force constant of 50 kcal mol^−1^ Å^−2^. Angles within the base and the P–C4′–P angle have 70 kcal mol^−1^ rad^−2^, whereas the angles that join the base to the backbone are softer (Section 2.5). Equilibrium bond lengths and angles were taken from the canonical B form,^53^ as in SIRAH.^35^ Torsions within the base keep the ring of beads planar. The energy of the torsions around the P–C4′ and C4′–N bonds comes from the two CMAPs (Sections 2.3 and 2.4) rather than from one-dimensional terms, except for the junction terms of Section 2.5. In the CMAP term (eq 3), *M*_ηθ_ and *M*_φχ_ are the correction maps of nucleotide *i*, which depend on its base *b*(*i*). Lennard-Jones parameters follow the Lorentz–Berthelot combination rules, except for the specific pairs of Sections 2.6 and 2.8. All bonded parameters are listed in Tables S1–S3.

### 2.3. Backbone: The η/θ Correction Map

The pseudotorsions η and θ are consecutive torsions that share the P_i_–C4′_i_–P_i+1_ atoms (Figure 2B), the geometry for which the CMAP term was designed.^50^ Each η/θ map is built as the difference between a target free-energy surface and the surface of the model without the map, so that the corrected model reproduces the target.

**Figure 2.**
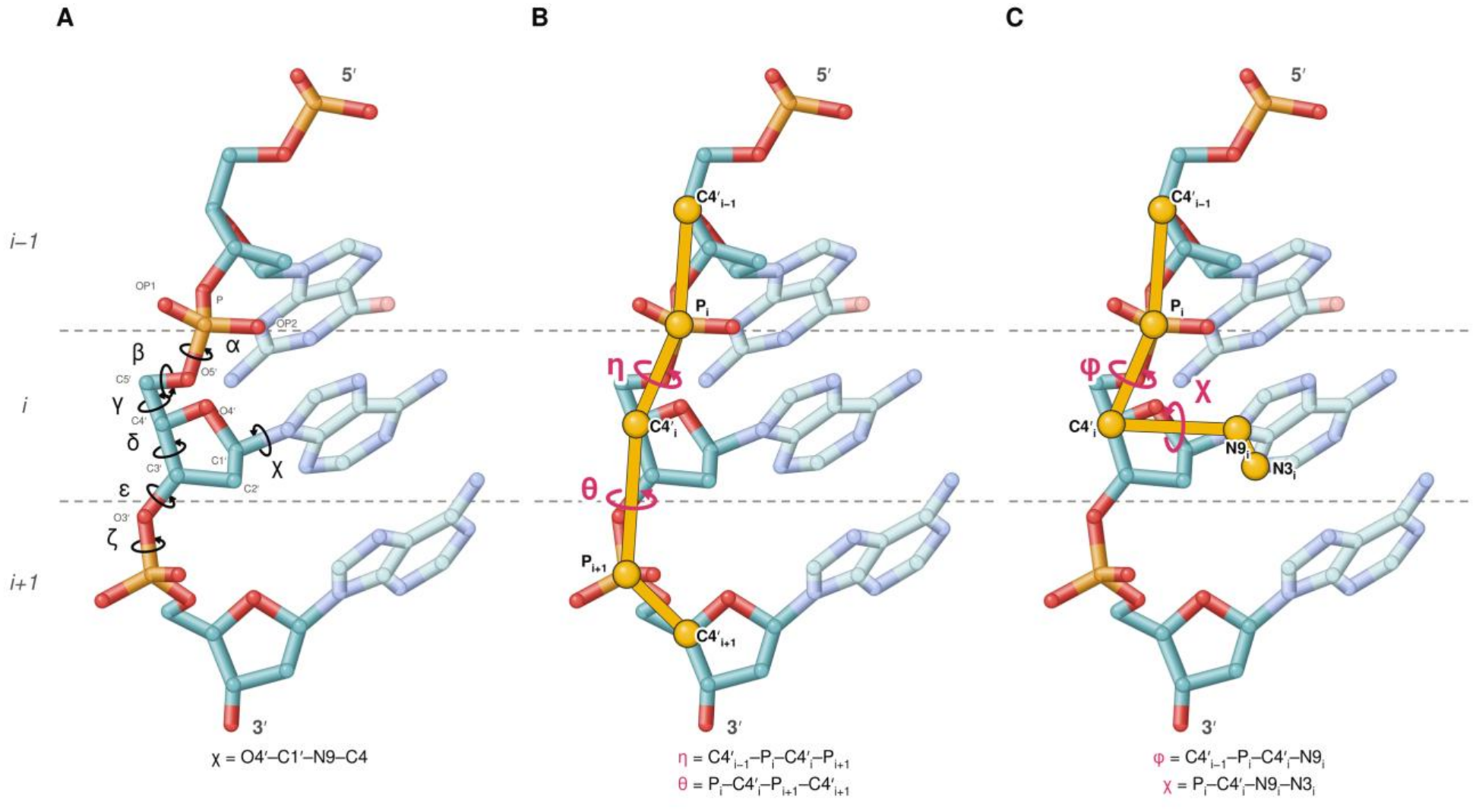
Torsions of the atomistic backbone and pseudotorsions of the model, on the trinucleotide G–A–A of 1BNA. (A) The six backbone torsions α–ζ and the glycosidic torsion χ. (B) The pseudotorsions η and θ, defined on the P and C4′ atoms, governed by the first CMAP. (C) The pseudotorsions φ and χ of the model, governed by the second CMAP; χ is shown for a purine (P–C4′–N9–N3) and is P–C4′–N1–O2 in pyrimidines.

#### Target

The target is anchored to the high-density regions (basins) of the experimental η–θ map of DNA and to the energy differences derived from their populations (Tables 2 and 3 of ref 44):

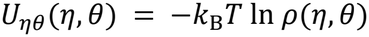

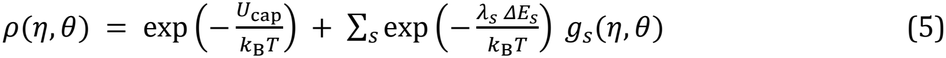

where ρ is a model density, the sum runs over the helical basin and the ten noncanonical basins, Δ*E*_s_ is the energy of basin *s* relative to the helical one (2.3–5.1 kcal/mol), *g*_s_ is a Gaussian centered on the basin with a width of one quarter of its extent in each direction, and *U*_cap_ = 7 kcal/mol sets the energy of the regions that are empty in the Protein Data Bank (PDB).^54^ The target is the same for the four bases: with 8 to 982 observations per noncanonical basin in the whole data set, the statistical noise of per-base maps exceeds the differences between bases. Two further decisions define it. First, the A and B forms are not separated beyond what the experimental map shows, because their difference lies in the sugar pucker, which the model does not represent. Second, the energies of the noncanonical basins are scaled by λ_s_ = 0.5. The PDB over-represents the B duplex, so that populations overestimate the cost of noncanonical states. Halving the gap keeps the helical basin as the global minimum and leaves the others 1.1–2.6 kcal/mol above it.

**Table 2.** Benchmark Systems*^a^*.

| **Label** | **PDB** | **System** | **DNA size** | **Salt** | **End restr.** | **Replicas × µs** |
|---|---|---|---|---|---|---|
| *B- and A-DNA* |  |  |  |  |  |  |
| 1BNA | 1BNA | B-DNA dodecamer d(CGCGAATTCGCG)<sub>2</sub> | 12 bp | 0.15 M | yes | 3 × 1 |
| 116D_015M | 116D | A-DNA dodecamer d(CCGTACGTACGG)<sub>2</sub> | 12 bp | 0.15 M | yes | 3 × 2 + 3 × 1 |
| 116D_3M | 116D | same | 12 bp | 3 M | yes | 6 × 1 |
| *Hairpin, junctions, and aptamer* |  |  |  |  |  |  |
| 1JVE | 1JVE | hairpin with a GAA loop (NMR) | 27 nt | 0.15 M | yes | 3 × 2 |
| 1NQS | 1NQS | Holliday junction d(TCGGTACCGA)<sub>4</sub> | 40 nt | 0.15 M | yes | 3 × 1 |
| 1M6G | 1M6G | same junction, second crystal form | 40 nt | 0.15 M | yes | 6 × 1 |
| 8Y0F | 8Y0F | aptamer sgc8c (NMR) | 41 nt | 0.15 M | yes | 6 × 1 |
| *Z-DNA* |  |  |  |  |  |  |
| 4OCB | 4OCB | d(CGCGCGCGCGCG)<sub>2</sub> | 12 bp | 3 M | yes | 3 × 1 |
| 3QBA | 3QBA | d(CGCGCG)<sub>2</sub> | 6 bp | 3 M | yes | 3 × 1 |
| 3QBA_015M | 3QBA | same | 6 bp | 0.15 M | yes | 3 × 1 |
| 3QBA_x3 | 3QBA | three stacked copies | 18 bp | 3 M | yes | 3 × 1 |
| 3QBA_x3_nodis | 3QBA | same | 18 bp | 3 M | no | 3 × 2 |
| 3WBO_x3 | 3WBO | d(CGCGCG)<sub>2</sub>, three stacked copies | 18 bp | 3 M | yes | 3 × 1 |
| 181D_x3 | 181D | d(CACGCG)·d(CGCGTG), three stacked copies | 18 bp | 3 M | yes | 3 × 1 |
| 2F8W_x3 | 2F8W | d(CACGTG)<sub>2</sub>, three stacked copies (held out) | 18 bp | 3 M | yes | 3 × 1 |
| *G-quadruplexes* |  |  |  |  |  |  |
| 7LL0_k | 7LL0 | parallel, four tetrads, 4 K<sup>+</sup> in the channel | 25 nt | 0.15 M | no | 3 × 2 |
| 7LL0_k_KCl | 7LL0 | same, KCl as bulk salt | 25 nt | 0.15 M | no | 6 × 1 |
| 1JPQ | 1JPQ | antiparallel, bimolecular, 5 K<sup>+</sup> | 2 × 12 nt | 0.15 M | no | 6 × 1 |
| 1JPQ_KCl | 1JPQ | same, KCl as bulk salt | 2 × 12 nt | 0.15 M | no | 6 × 1 |
| 352D | 352D | parallel, tetramolecular d(TGGGGT)<sub>4</sub>, 4 Na<sup>+</sup> | 4 × 6 nt | 0.15 M | no | 6 × 1 |
| 6ZTE | 6ZTE | quadruplex–duplex junction (NMR), 2 K<sup>+</sup> placed | 36 nt | 0.15 M | duplex | 6 × 1 |
| *Large systems* |  |  |  |  |  |  |
| mini-mini | — | DNA minicircle (random sequence) | 182 bp | 0.15 M | no | 3 × 1 |
| 1KX5 | 1KX5 | nucleosome core particle (974 protein residues) | 147 bp | 0.15 M | yes | 3 × 1 |
| 7X7Q | 7X7Q | Holliday junction–RuvA complex, truncated (1,083 protein residues; cryo-EM) | 102 nt | 0.15 M | yes | 3 × 1 |

<sup>*a*</sup>Labels are those used in the figures. Salt is NaCl unless indicated. End restr.: distance restraints on the Watson–Crick contacts of the terminal base pairs (Section 2.9). 4OCB, 3WBO, and 181D supplied the Z equilibrium angles (Section 2.7); 2F8W was not used to derive or tune any parameter. For structures solved by NMR, the reference is the first model of the ensemble.

**Table 3.** Summary of the ηθDNA Benchmark over the First Microsecond*^a^*.

| **System** | **Replicas** | **Core RMSD (Å)** | **η/θ in exp. basin (%)** | **η/θ outside catalog (%)** | **φ/χ in exp. basin (%)** | **WC pairs (%)** |
|---|---|---|---|---|---|---|
| *B- and A-DNA* |  |  |  |  |  |  |
| 1BNA | 3 | 2.1 ± 0.0 | 95.7 ± 0.2 | 0.2 ± 0.1 | 98.8 ± 0.2 | 96 ± 1 |
| 116D_015M | 6 | 2.9 ± 0.5 | 96.4 ± 3.8 | 1.3 ± 1.4 | 98.1 ± 1.2 | 69 ± 12 |
| 116D_3M | 6 | 2.6 ± 0.1 | 88.8 ± 5.6 | 1.5 ± 0.8 | 98.4 ± 0.9 | 59 ± 11 |
| *Hairpin, junctions, and aptamer* |  |  |  |  |  |  |
| 1JVE | 3 | 2.4 ± 0.1 | 93.6 ± 1.4 | 4.6 ± 0.2 | 98.8 ± 0.9 | 83 ± 4 |
| 1NQS | 3 | 3.6 ± 0.1 | 74.0 ± 1.9 | 6.1 ± 2.8 | 96.1 ± 1.2 | 77 ± 2 |
| 1M6G | 6 | 3.8 ± 0.6 | 70.9 ± 1.9 | 4.8 ± 1.3 | 98.0 ± 2.0 | 71 ± 6 |
| 8Y0F | 6 | 4.4 ± 0.5 | 59.5 ± 4.7 | 7.8 ± 1.8 | 89.6 ± 4.1 | 32 ± 11 |
| *Z-DNA* |  |  |  |  |  |  |
| 4OCB | 3 | 3.0 ± 0.1 | 85.5 ± 10.1 | 5.3 ± 3.8 | 61.4 ± 5.0 | 65 ± 25 |
| 3QBA | 3 | 2.5 ± 0.3 | 76.0 ± 4.9 | 11.7 ± 2.0 | 59.4 ± 5.6 | 51 ± 12 |
| 3QBA_015M | 3 | 2.7 ± 0.6 | 74.3 ± 8.0 | 10.7 ± 4.0 | 58.3 ± 9.8 | 62 ± 8 |
| 3QBA_x3 | 3 | 2.6 ± 0.1 | 86.4 ± 7.6 | 5.8 ± 2.9 | 68.3 ± 5.4 | 76 ± 8 |
| 3QBA_x3_nodis | 3 | 2.9 ± 0.2 | 85.4 ± 3.4 | 6.4 ± 1.3 | 70.6 ± 1.9 | 72 ± 4 |
| 3WBO_x3 | 3 | 2.8 ± 0.1 | 83.8 ± 0.9 | 6.1 ± 1.6 | 65.6 ± 1.5 | 70 ± 12 |
| 181D_x3 | 3 | 3.1 ± 0.1 | 71.9 ± 5.5 | 9.1 ± 2.3 | 71.2 ± 6.4 | 62 ± 7 |
| 2F8W_x3 (held out) | 3 | 3.4 ± 0.1 | 66.0 ± 4.6 | 9.0 ± 1.0 | 73.7 ± 8.0 | 62 ± 5 |
| *G-quadruplexes* |  |  |  |  |  |  |
| 7LL0_k | 3 | 2.4 ± 0.2 | 66.6 ± 1.4 | 29.3 ± 0.8 | 94.6 ± 1.3 | — |
| 7LL0_k_KCl | 6 | 2.9 ± 0.3 | 66.4 ± 5.1 | 29.6 ± 1.1 | 95.0 ± 1.1 | — |
| 1JPQ | 6 | 3.4 ± 0.4 | 73.1 ± 3.7 | 9.7 ± 3.5 | 69.0 ± 3.3 | — |
| 1JPQ_KCl | 6 | 3.4 ± 0.3 | 72.3 ± 2.8 | 9.5 ± 3.4 | 71.3 ± 3.3 | — |
| 352D | 6 | 1.7 ± 0.1 | 69.6 ± 4.3 | 3.6 ± 1.2 | 98.7 ± 2.4 | — |
| 6ZTE | 6 | 4.1 ± 0.5 | 84.8 ± 3.7 | 17.2 ± 0.8 | 93.1 ± 1.2 | 56 ± 12 |
| *Large systems* |  |  |  |  |  |  |
| mini-mini | 3 | 5.6 ± 0.3<sup>*b*</sup> | 98.1 ± 0.1 | 0.2 ± 0.0 | 99.6 ± 0.1 | 94 ± 0 |
| 1KX5 | 3 | 3.3 ± 0.2 | 94.2 ± 0.8 | 2.1 ± 0.5 | 97.4 ± 0.3 | 86 ± 2 |
| 7X7Q | 3 | 4.0 ± 0.2 | 81.2 ± 3.2 | 2.8 ± 1.1 | 95.9 ± 1.8 | 51 ± 8 |

<sup>*a*</sup>Mean ± standard deviation over replicas of the averages over 0–1000 ns, including the replicas that were later extended to 2 µs. Systems are defined in Table 2 and quantities in Section 2.12; η/θ outside catalog: time in which η/θ lies outside every basin of the experimental map (ref 44), averaged over nucleotides. <sup>*b*</sup>With respect to the starting model, which is not an experimental structure.

#### Reference surface

The free-energy surface of the uncorrected model, *F*_US_(η, θ), with zero one-dimensional torsional terms on η and θ and without the map, was computed for each base by two-dimensional umbrella sampling on a minimal model compound: one nucleotide flanked by the backbone beads of its neighbors (the C4′ bead on the 5′ side and the P and C4′ beads on the 3′ side), solvated in WT4 with two Na^+^ counterions. The grid covers −180° to 180° in steps of 10° on both coordinates (1,369 windows). In each window the two torsions were restrained with a harmonic potential of 150 kcal mol^−1^ rad^−2^ (linear beyond ±50°), and the system was minimized for 1,000 steps, equilibrated for 0.2 ns, and sampled for 2 ns at 298 K and 1 bar with a 10-fs time step, saving the torsions every 0.5 ps. The windows were combined with the weighted histogram analysis method^55,56^ using periodic bins of 2.5° aligned with the window centers, and the result was Boltzmann-averaged onto the CMAP nodes.

#### Correction map (CMAP)

Each map is a 24 × 24 grid with 15° spacing, interpolated by AMBER with bicubic splines, and is assigned to every nucleotide bonded to a neighbor on both sides: *N* − 2 terms in a linear strand of *N* nucleotides and *N* in a closed circle. In the model, η and θ carry no one-dimensional torsional terms (force constants set to zero in the parameter file), so that the CMAP is the only torsional potential acting on them. The map of base *x* is then

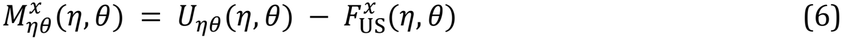

shifted to a minimum of zero. Because the map depends only on η and θ, the corrected model reproduces the target exactly in the model compound. In a polymer, however, the realized distribution also depends on the context, and is assessed by simulation (Section 3.2).

### 2.4. Glycosidic Bond: The φ/χ Correction Map

The glycosidic torsion of the model is χ = P_i_–C4′_i_–N_i_–B_i_, where B is the N3 bead of purines or the O2 bead of pyrimidines (Figure 2C). Since the model has no C1′ atom, this torsion includes the position of the phosphate and is not equivalent to the atomistic χ (O4′–C1′–N–C): the orientation of the base that it encodes depends on the conformation of the backbone. We measured χ, together with φ = C4′_i−1_–P_i_–C4′_i_–N_i_, the torsion that precedes it, on the 51,231 nucleotides of the data set for which it is defined. Three populations appeared, and they separate along φ: *anti* nucleotides of the B type have φ ≈ 65–70° (85–93% of the data, depending on the base), whereas the cytosines of Z-DNA (φ ≈ 355°) and *syn* guanines (φ ≈ 0°) lie in a different region. As a consequence, the same glycosidic state can correspond to different values of the model χ: a Z-DNA cytosine is *anti*, but its χ is ∼125°, compared with ∼195° for a B-type nucleotide. A one-dimensional potential on χ, derived from a data set dominated by B-DNA, cannot favor both. Fortunately, φ and χ are consecutive torsions sharing the P_i_–C4′_i_–N_i_ atoms, the same geometry as η and θ, which allowed us to couple them through a second CMAP. As for η and θ, φ and χ carry no one-dimensional torsional terms.

The target is the conditional free energy of χ given φ, derived per base from the PDB (eq 7), and the reference is the equivalent conditional surface of the model (eq 8), the map being their difference (eq 9):

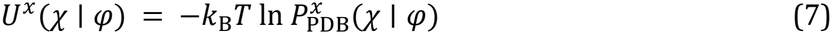

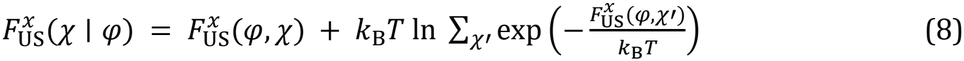

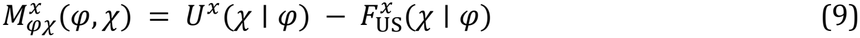

The conditional form avoids imposing the distribution of φ twice, since it is already determined by the η/θ map: φ and η rotate about the same P–C4′ bond, and φ ≈ η + 255° with a circular standard deviation of 14–17° in the PDB. *P*_PDB_(χ|φ) was estimated with a product of von Mises kernels (κ = 20, ≈13° width), shrunk toward the one-dimensional distribution of χ in φ bins with few observations, and capped at 7 kcal/mol. Unlike the η/θ target, it was not rescaled, because the over-representation of B-DNA in the PDB mainly affects the populations of backbone states, that is, the distribution of φ, which the conditional form removes. *F*_US_(φ, χ) was obtained by umbrella sampling as in Section 2.3, with the η/θ map in place. The four φ/χ maps are applied to every nucleotide with a 5′ neighbor: *N* − 1 terms in a linear strand of *N* nucleotides and *N* in a closed circle.

### 2.5. Base–Backbone Junction

The three angles that join the base to the backbone (C4′–N–base, N–C4′–P, and C4′–P–C4′) required specific attention. With the force constant used for the remaining angles (70 kcal mol^−1^ rad^−2^) and equilibrium values of the B form, no combination of torsional terms preserved the backbone of Z-DNA: the angle energy of a Z-DNA crystal geometry was about six times that of a B-DNA one, and the Z backbone was lost during energy minimization. The widths of these angles in the PDB (standard deviations of 6–8° for *anti* nucleotides) correspond to force constants of 15–27 kcal mol^−1^ rad^−2^. We adopted 20 kcal mol^−1^ rad^−2^ for the three classes, without changing their equilibrium values, and computed the reference surfaces of both CMAPs with this setting, so that maps and angles are consistent.

Three additional elements complete the junction. (i) Guanine requires softer angles than the general junction setting. Its C4′–N9–N3 and C4′–N9–N7 angles use a force constant of 5 kcal mol^−1^ rad^−2^, and its P–C4′–N and N–C4′–P_i+1_ angles use 10 kcal mol^−1^ rad^−2^, with equilibrium values of 89.0° and 86.8°, respectively. Because the model lacks C1′, the C4′–N9–N3 angle changes with base rotation (118 ± 8° in *anti* and 75 ± 6° in *syn* guanines of the PDB), so a stiff angle would act as a hidden penalty against *syn*. (ii) An improper torsion P_i_–N_i_–C4′_i_–P_i+1_ (*k*_t_ = 4 kcal mol^−1^, *n* = 1, γ = 60°) preserves the handedness of the C4′ bead, which could otherwise invert in *syn* guanines because of the soft angles. (iii) Two torsions B_i_–N_i_–C4′_i_–P_i+1_ (*k*_t_ = 10 kcal mol^−1^, *n* = 2), one for each base bead bonded to N, orient the base with respect to the 3′ side of its own backbone. These are the only one-dimensional torsions acting on the C4′–N bond. Without them, base pairs in A-form duplexes tilted by 40–50° and opened within tens of nanoseconds.

### 2.6. Base Pairing and Stacking

Bases interact through the Lennard-Jones and Coulomb terms of eq 4. To modulate the strength of each kind of pair, the well depth ε_ij_ of the bead pairs that mimic hydrogen bonds is set individually, with *R*_ij_ kept at the sum of the bead radii (3.2–3.4 Å). The depths are 0.975 kcal/mol for the three contacts of the C·G Watson–Crick pair (N4–O6, N3–N1, and O2–N2) and 0.866 kcal/mol for the two of the A·T pair (N6–O4 and N1–N3); 0.775 kcal/mol for the G·T wobble pair; 0.837 kcal/mol for the A·T Hoogsteen pair; 0.671 kcal/mol for the G·G Hoogsteen contacts of G-tetrads (N1–O6 and N2–N7); and 0.707 and 0.671 kcal/mol for the G·A and A·A sugar-edge contacts (Table S4). The order C·G > A·T (Watson–Crick) > A·T (Hoogsteen) > G·T > G·A > A·A ≈ G·G was chosen on qualitative grounds and has not been calibrated against thermodynamic data. There is no dedicated stacking term: stacking results from the Lennard-Jones interactions among the base beads. The interactions of DNA beads with SIRAH proteins, ions, and water use the SIRAH parameters, including the corrections for the contacts between phosphates and the side chains of lysine and arginine.^39^

### 2.7. Assignment of Z-DNA Nucleotides

In Z-DNA the geometry of the junction differs from that of right-handed DNA beyond what a common set of equilibrium angles can accommodate with the force constants of Section 2.5. Z-form nucleotides are therefore assigned when the topology is built, from the geometry of the input structure. A guanine is assigned to the Z form if its base is *syn* and its backbone is Z-like. The first condition is evaluated on the angles around the glycosidic nitrogen, which must be closer, by at least 10° on average, to the Z reference values than to the standard ones. The second is that η/θ of the input structure falls in basin Ia. Where η/θ is undefined (strand ends) or outside every cataloged basin, the backbone angles decide, with the same 10° criterion. A cytosine is assigned if it is bonded to an assigned guanine and its junction angles are closer to the Z values. Assigned nucleotides receive Z equilibrium values for six junction angles each (the averages over the fully Z nucleotides of the CG-mapped crystals 4OCB, 3WBO, and 181D, see Table S5) and a variant of the η/θ map in which basin Ia (guanine) or IV (cytosine) is as deep as the helical basin (Figure 3). The φ/χ map is the same for all nucleotides. A *syn* guanine with a right-handed backbone, as in the tetrads of G-quadruplexes, is not assigned. The torsions (iii) of Section 2.5 are omitted in assigned nucleotides. This procedure is analogous to assigning protonation states or secondary structure when building a system. As a consequence, the model maintains Z-DNA but does not describe the B–Z transition.

**Figure 3.**
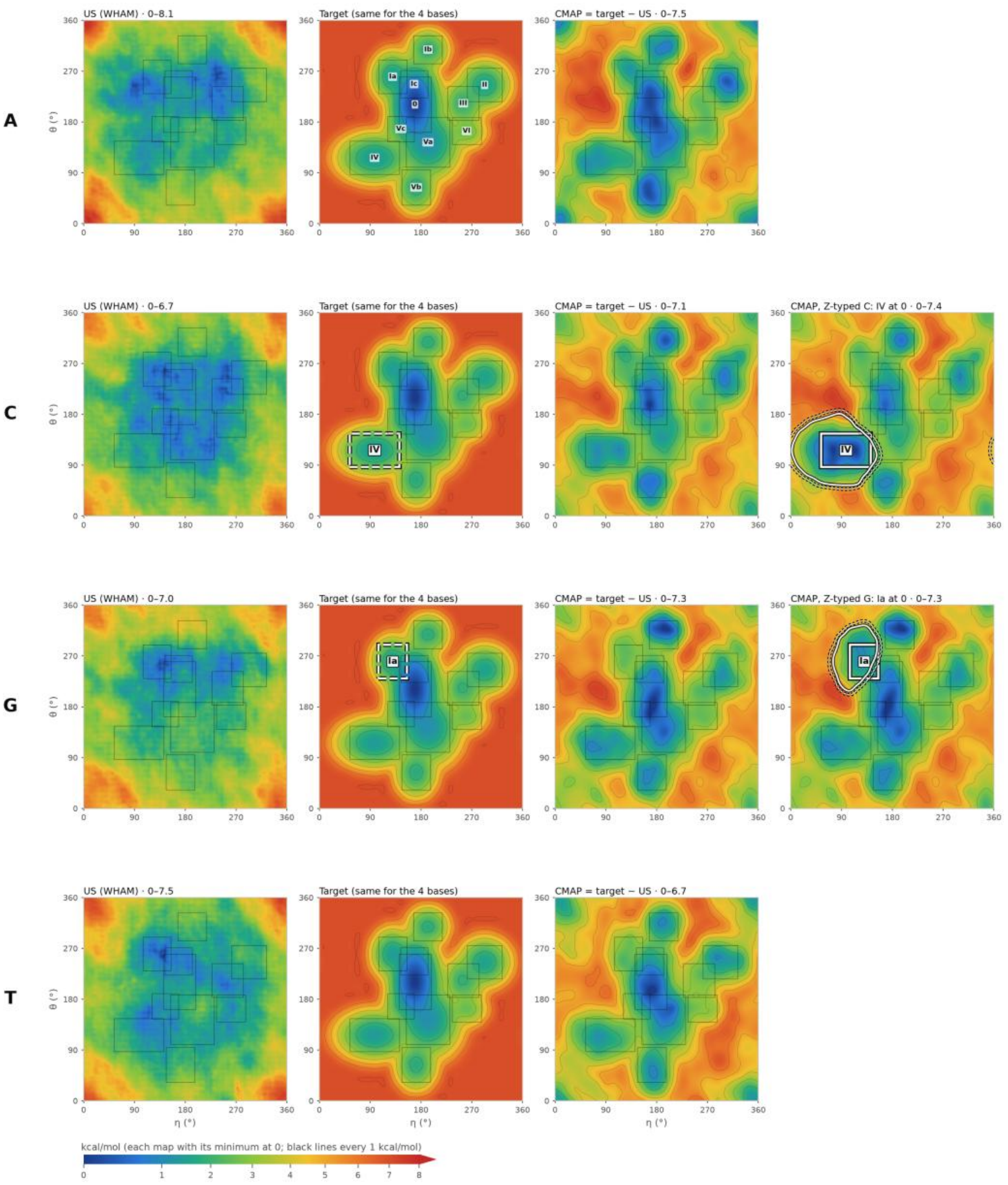
Construction of the η/θ correction maps. Rows correspond to adenine (A), cytosine (C), guanine (G), and thymine (T). First column: free-energy surface of the uncorrected model from two-dimensional umbrella sampling (US; 1,369 windows per base) and WHAM. Second column: target surface (eq 5), common to the four bases; the boxes delimit the helical basin (0) and the ten noncanonical basins of the experimental η–θ map of DNA (ref 44), labeled in the top row. Third column: resulting correction map (eq 6). Fourth column (C and G only): variant used for the nucleotides assigned to the Z form (Section 2.7), *syn* guanines with a Z-like backbone and the cytosines bonded to them. In this variant the target at the center of basin IV (cytosine; η = 105°, θ = 120°) or Ia (guanine; η = 135°, θ = 255°) is lowered from 1.40 to 0.02 kcal/mol and from 1.42 to 0.04 kcal/mol, respectively (dashed box in the second column, solid box in the fourth). White contours mark where the variant is 0.5 (dashed) and 1 kcal/mol (solid) below the standard map. Maps are drawn on 0–360° axes with the bicubic interpolation used by AMBER; each has its minimum at zero. The color scale is nonlinear (power law, γ = 0.7) to resolve the low-energy region; black contours are drawn every 1 kcal/mol.

### 2.8. Channel Cations of G-Quadruplexes

The SIRAH K^+^ and Na^+^ beads represent hydrated ions and do not fit between the tetrads of a G-quadruplex. We defined two cation types for the channel, KW4 and NW4, identical to the SIRAH ions except for their Lennard-Jones radii toward the beads that line the channel and toward each other. The cation–O6 pair has *R*_ij_ = 2.80 Å (K^+^) or 2.50 Å (Na^+^), with unchanged well depths (Table S4). Because these are separate types, the corrections act only on the ions placed in the channel, and the bulk electrolyte always uses the SIRAH ions. Channel cations present in the experimental structure are kept at their positions. Otherwise, one cation should be placed between each pair of stacked tetrads (K^+^) or in the plane of each tetrad (Na^+^).

### 2.9. Simulation Protocol

Topologies were built with tleap, and the CMAP terms, junction parameters, and Z assignments were added with ParmEd.^57,58^ Each system was solvated in a truncated octahedron of WT4 with a 20 Å margin, neutralized with Na^+^, and brought to 0.15 M NaCl. The Z-DNA systems and one of the A-DNA systems were instead simulated in 3 M NaCl, the condition in which the Z form of alternating d(CG) sequences is stable in solution.^59^ Solvent and ions are explicit: the WT4 CG water^36^ and the SIRAH ions (except for the channel cations of G-quadruplexes, Section 2.8), with electrostatics computed with particle mesh Ewald.^60^ No constraints were applied. All simulations were run with AMBER 24 or AMBER 22^57,61^. Energy minimization (1,500 steps) and a 750 ps equilibration with a 10 fs time step were run with the solute restrained to the experimental positions (10 kcal mol^−1^ Å^−2^). During equilibration the target temperature was raised from 0 to 100 K in 125 ps and to 298 K in the next 125 ps. Restraining the solute during minimization matters for noncanonical structures: an unrestrained minimization from the mapped crystal relaxed the strain of the CG terms and distorted Z-DNA before the dynamics started. The 3 M systems were first compressed at constant pressure until the volume stabilized. Production runs used a 20 fs time step in the NPT ensemble at 298 K and 1 bar, with Langevin dynamics (collision frequency 50 ps^−1^), a Monte Carlo barostat,^62^ and a 12 Å cutoff for direct-space interactions. Coordinates were saved every 100 ps. The two nucleoprotein complexes followed the multistage protocol recommended for SIRAH proteins^38^ (two restrained minimizations, 5 ns of restrained equilibration with a temperature ramp, and 25 ns with only the backbone restrained) and were simulated at 300 K.

To prevent fraying, the terminal base pairs of duplexes were held by flat-bottom distance restraints on the bead pairs of their Watson–Crick hydrogen bonds (no penalty at 3.0 Å, harmonic with 5 kcal mol^−1^ Å^−2^ between 2 and 5 Å, linear beyond), a milder version of the restraints on the capping base pairs used with the original SIRAH model.^35^ G-quadruplexes, the minicircle, and one Z-DNA control ran without restraints (Table 2).

### 2.10. Benchmark Systems

The benchmark comprises 24 systems built from 17 PDB entries and one model (Table 2; compositions in Table S6): the Drew–Dickerson B-DNA dodecamer;^63^ an A-DNA dodecamer^64^ at two salt concentrations; a hairpin;^65^ two crystal forms of a Holliday junction;^66,67^ the 41-nucleotide aptamer sgc8c;^68^ five Z-DNA structures;^69–73^ four G-quadruplexes of parallel, antiparallel, and mixed quadruplex–duplex topology;^74–77^ a 182-base-pair minicircle; the nucleosome core particle;^78,79^ and the complex of a Holliday junction with RuvA.^80^ The RuvA complex was truncated from the RuvA–RuvB–junction complex of 7X7Q: the four RuvB subunits and domain III of RuvA (residues 136–201, which binds RuvB and is modeled in four of the eight chains) were removed, and the two 40-nt strands were shortened to 25 nt by removing the 15 nucleotides that extend into RuvB, leaving the RuvA octamer (1,083 residues) bound to 102 nt. The Z-DNA hexamers were simulated as 18-base-pair duplexes, built by stacking three copies of the hexamer as they stack in the crystals (3QBA was also simulated as the isolated hexamer). The A-DNA dodecamer was crystallized by vapor diffusion from sodium cacodylate (pH 6.5) with spermine and cobalt hexammine,^64^ not from NaCl. Thus, neither simulated salt concentration reproduces those conditions, and 3 M NaCl is used only as a way of lowering the water activity, which favors the A form. Proteins were mapped to the SIRAH representation with SIRAH Tools^81^ with its default protonation states (Asp, Glu, Lys, and Arg charged; His neutral). Every system was simulated in three independent replicas of 1 μs started with different random seeds. After a convergence analysis (Section 3.8), three more replicas were added for nine systems, and the replicas of four systems were extended to 2 μs, for a total of 99 replicas and 111 μs.

### 2.11. Simulations with the Native SIRAH DNA Model

Nine systems (1BNA, 116D at both salt concentrations, 4OCB, 1JVE, 1NQS, 1KX5, 7X7Q, and the parallel G-quadruplex 352D) were also simulated with the DNA model distributed with SIRAH 2.3,^35,38,40^ which we developed in 2010 and refer to herein as the native SIRAH model. The systems were built from the same structures, with the same water model, salt concentration, proteins, restraints (applied to the same bead pairs), and simulation protocol, in three replicas of 1 μs. The native model has no beads on the Hoogsteen edge, so in 352D the tetrads are held together only by base stacking and by the SIRAH Na^+^ ions in the channel.

### 2.12. Analysis

All quantities were computed against the CG mapping of the experimental structure. The core root-mean-square deviation (RMSD) includes all the DNA beads except those of the first and last nucleotide of each strand. The fraction of time in the experimental basin is, for each nucleotide, the percentage of frames in which η/θ falls in a basin of ref 44 that contains the experimental value, averaged over nucleotides. The same is done for φ/χ with a catalog of basins built from the PDB data of Section 2.4. A native base pair counts as formed in a frame when all of its hydrogen-bond bead pairs are closer than 4.5 Å, where native pairs are those of the experimental structure, excluding the terminal ones. In G-quadruplexes we also report the RMSD of the guanines of the tetrads, the median of their Hoogsteen distances, and the number of cations in the channel (those with at least four O6 beads within 3.5 Å). The A and B forms are distinguished by the RMSD of the core backbone to the CG mappings of 116D and 1BNA. For the comparison between models, all measurements use the beads common to both, P and the Watson–Crick edge: core RMSD, native pairs, helical twist per step, groove widths from interstrand P–P distances,^82^ the fraction of native protein–DNA contacts (bead pairs within 6 Å in the initial structure and within 7.5 Å in a frame), and the RMSD of the protein C_α_ beads. The grooves are named by the edges of the base pairs they expose (the major groove faces N7/C5 and the minor groove faces N3/O2), not by their width, and they are identified by the strand polarity of the interstrand P–P pairs, so the same definition applies to every form. In A-DNA the major groove is the narrow and deep one and the minor groove the wide and shallow one (2.7 and 10.2 Å in the CG mapping of 116D), the reverse of B-DNA (10.6 and 3.8 Å in 1BNA), while in Z-DNA the minor groove is narrow (2.3 Å in 4OCB) and the major groove is a nearly flat surface (15.2 Å). Unless noted, values are the mean and the standard deviation over replicas of per-replica averages. Analyses used cpptraj^83^ and in-house scripts, and molecular images were rendered with PyMOL.^84^

### 2.13. Software: Builder, Backmapping, and Web Application

The model is distributed with a set of command-line tools. The builder takes an atomistic PDB file of DNA, or of a DNA–protein complex, and produces the topology and coordinates of the solvated system, the input files of the protocol of Section 2.9, the restraint file, and a restartable run script. It maps the DNA, places the channel cations of G-quadruplexes, calls tleap, and adds the CMAPs, the junction terms, and the Z assignments, reporting each decision in a summary file.

The backmapping tool converts CG frames to atomistic coordinates. The beads give the positions of the base atoms, C4′, and P, while the remaining heavy atoms are reconstructed from internal coordinates, as in SIRAH Tools,^81^ followed by the addition of hydrogens and a short energy minimization. A single B-DNA template for the sugar and backbone misplaces the atoms of noncanonical nucleotides, so the tool uses four templates taken from crystal structures: B (*anti*, C2′-endo; from 1BNA), A (*anti*, C3′-endo; 116D), *syn* (*syn* guanine, C2′-endo; 1JPQ), and Z (*syn* purine with C3′-endo sugar or *anti* pyrimidine with the Z backbone; 181D). Every nucleotide of every frame is built with each template compatible with its glycosidic orientation, and the one that best fits the beads not used in the construction is kept. The fit compares the position of C1′ given by the template with the one implied by the base and checks the O5′–P and O3′–P bond lengths. SIRAH proteins are reconstructed with the SIRAH procedure.

Mapping and backmapping are also available in a web application (https://danslab.xyz/etathetadna/) in which the same Python code runs in the browser, compiled to WebAssembly with Pyodide,^85^ with structures displayed with NGL.^86^ Files are processed on the user’s computer and are not uploaded. The application (i) converts an atomistic PDB file into the CG model, including channel cations, and returns a package to build the system locally, (ii) converts CG frames or trajectories into atomistic structures with the four templates, and (iii) documents the model and the tools and provides them for download.

## 3. RESULTS AND DISCUSSION

### 3.1. Correction Maps

Figure 3 shows, for each base, the η/θ free-energy surface of the uncorrected model, the target, and the resulting map. Without the map and without one-dimensional torsional terms on η and θ, the model compound explores most of the η–θ plane within about 5 kcal/mol, and its minima lie outside the helical basin, near regions Ia, II, and III. Clearly, the bonded and nonbonded terms alone do not favor the B-type backbone. These uncorrected surfaces reach 6.7–8.1 kcal/mol only at the corners of the plane and are very similar for the four bases. Because the target is common to the four bases (Section 2.3) and capped at 7 kcal/mol, the four maps (amplitudes of 6.7–7.5 kcal/mol) differ only through the uncorrected surfaces and share their main features: a deep well on the helical basin, shallower wells on the noncanonical basins, and a penalty elsewhere. In the variants used for nucleotides assigned to the Z form (Section 2.7), the target at the center of basin IV (cytosine) or Ia (guanine) drops from 1.4 kcal/mol to the level of the helical basin, which lowers the map by 0.5–1 kcal/mol around that basin only. Because the uncorrected surfaces are comparatively flat, the maps largely resemble the target, and their remaining differences from it mirror the features of the uncorrected surfaces (Figure 3, first and third columns).

The φ/χ maps are shown in Figure 4. The joint surface of the uncorrected model is dominated by φ, with a barrier of 9–11 kcal/mol at φ ≈ 270°, but once the dependence on φ is removed the conditional surface is nearly flat (within 2.8–4.4 kcal/mol): with the junction angles of Section 2.5, the model has little intrinsic preference for a glycosidic orientation, and the map is close to the target. The target has a band at χ ≈ 200° that corresponds to the *anti* orientation of B-type nucleotides for most values of φ, and base-specific wells where the backbone is Z-like. Relative to *anti*, the alternative orientation costs 3.6–4.4 kcal/mol with a B-type backbone (φ = 65°) for the four bases, but is favored by 0.9 kcal/mol for *syn* guanine and by 0.5 kcal/mol for the χ ≈ 120° state of cytosine when the backbone is Z-like (φ = 0°). For adenine and thymine, the two orientations are then nearly isoenergetic (+0.5 and +0.1 kcal/mol). This means that the map encodes the alternation of Z-DNA (*syn* purines and Z-type pyrimidines) as a property that follows from the backbone.

**Figure 4.**
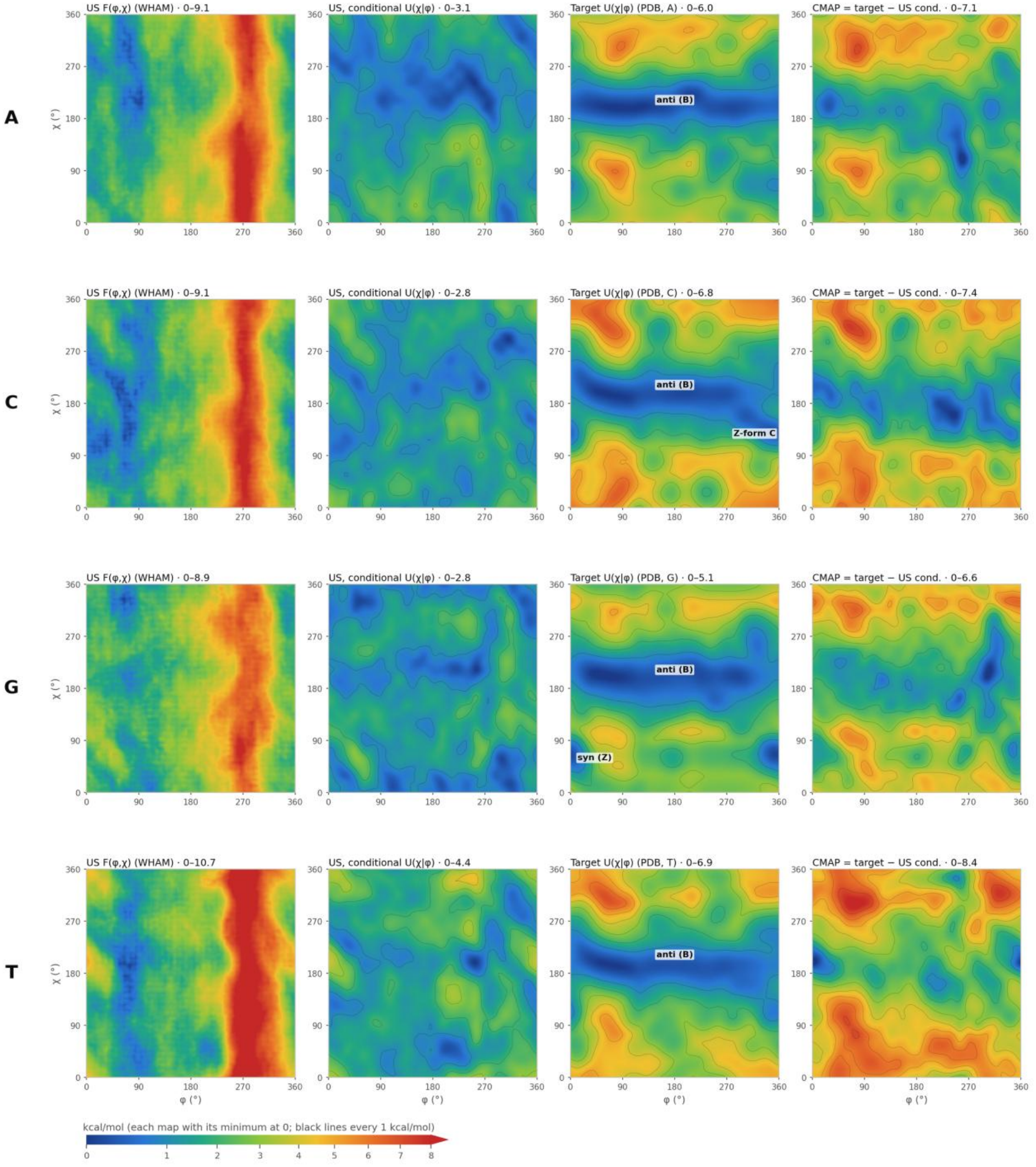
Construction of the φ/χ correction maps. Rows correspond to adenine (A), cytosine (C), guanine (G), and thymine (T). First column: joint free-energy surface *F*_US_(φ, χ) of the model, obtained by umbrella sampling and WHAM. Second column: conditional surface *F*_US_(χ|φ) (eq 8), in which each φ column is normalized separately; this is the quantity subtracted. Third column: target *U*(χ|φ) derived from the PDB for each base, with the *anti* band of B-type nucleotides and the wells of Z-form cytosine and *syn* guanine labeled. Fourth column: correction map (eq 9). Same color scale and conventions as in Figure 3.

### 3.2. Overview of the Benchmark

Across the 23 systems with an experimental structure, which span canonical duplexes, noncanonical motifs, and protein–DNA complexes, we found that ηθDNA preserves the overall fold and keeps the backbone largely within the η/θ basins of the experimental structures. Table 3 summarizes the 99 replicas, Figure 5 shows the time course of the core RMSD, Figure 6 the final structures superimposed on the experimental ones, and Figure 7 the η/θ distributions. Over the first microsecond, the average core RMSD ranges from 1.7 ± 0.1 Å (the tetramolecular quadruplex 352D) to 4.4 ± 0.5 Å (the aptamer 8Y0F).

**Figure 5.**
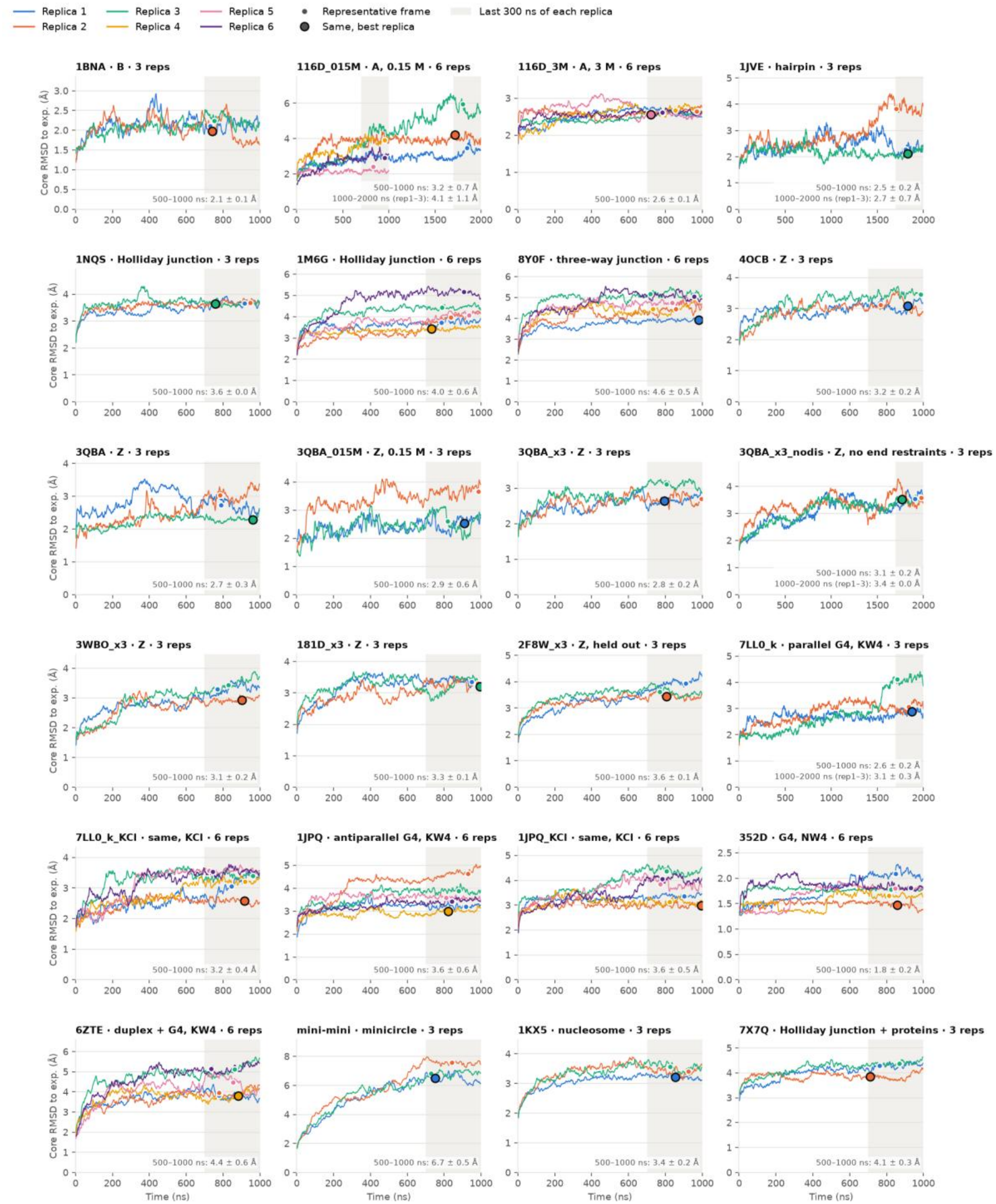
Core RMSD to the experimental structure along the simulations of the 24 systems (5 ns moving average), one color per replica; the core comprises the DNA beads with an experimental position, excluding the first and last nucleotide of each strand. Replicas 1–3 of 116D_015M, 1JVE, 7LL0_k, and 3QBA_x3_nodis were extended to 2 μs, and the x axis of each panel spans its longest replica. The shaded band marks the last 300 ns of each replica. The dots mark the representative frame of each replica, the one in that window whose (unsmoothed) RMSD is closest to the window mean, or the most B-like frame for 116D_015M; the dot with a black edge is the best replica, shown in Figure 6. The mean ± standard deviation over replicas for 500–1000 ns (and 1000–2000 ns in the extended systems) is given in each panel. Labels as in Table 2.

**Figure 6.**
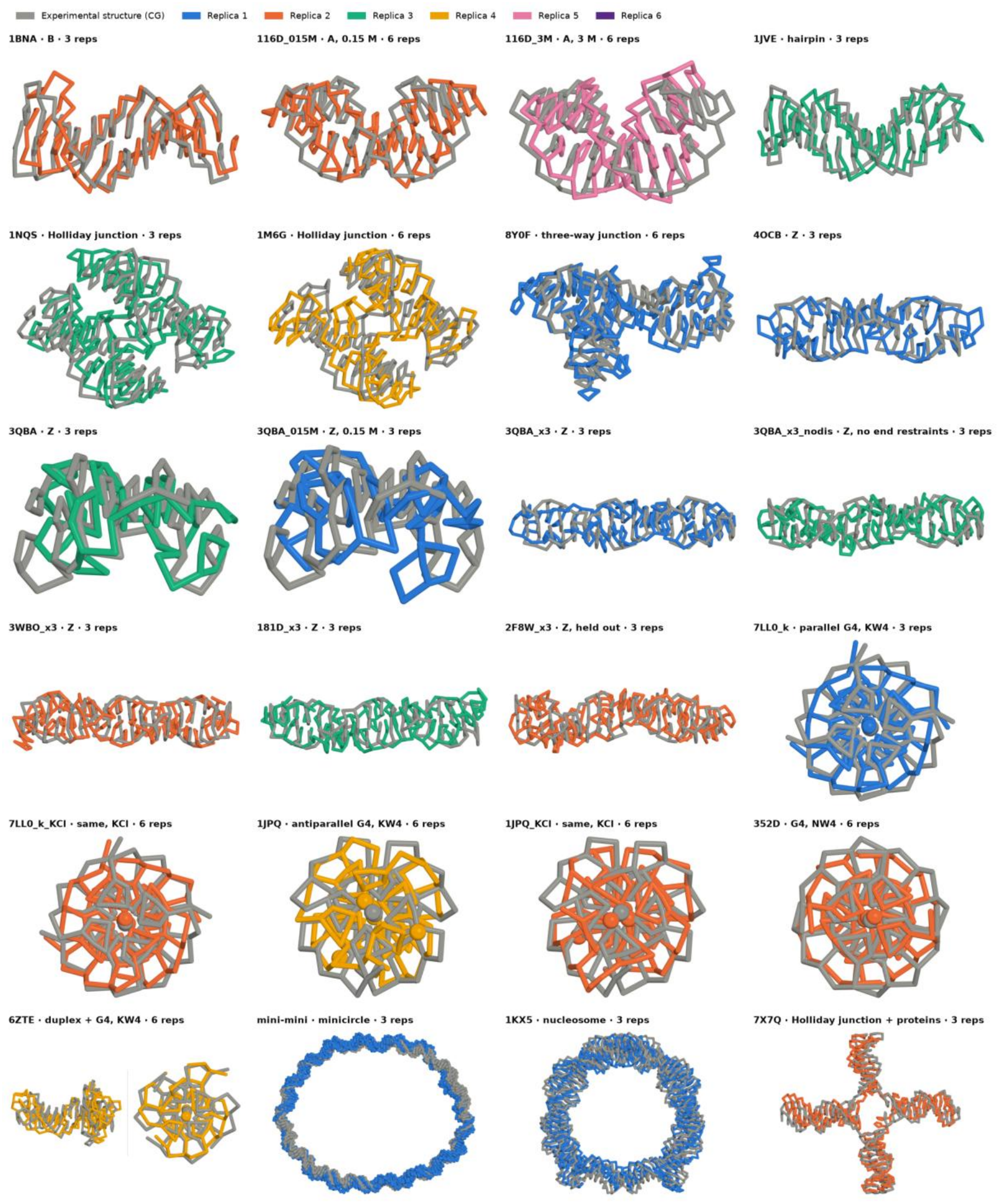
Simulated structures superimposed on the experimental ones (gray). For each system, one frame of the best replica (lowest average core RMSD over its last 300 ns), colored by replica number as in Figure 5; the frame is the one whose core RMSD is closest to the average of that window. For 116D_015M, where the A→B transition is expected, the best replica is the one with the largest B-form fraction, and its frame is the most B-like of the window. Only DNA and the channel cations (spheres) are shown, with the beads joined by sticks. Each structure is fitted on the core beads and viewed along the smallest principal axis of the experimental structure, except the G-quadruplexes: only the guanines of the tetrads are fitted and drawn, viewed along the axis of the channel, and for 6ZTE the duplex with the loops (left) and the tetrads (right) are shown separately, each fitted on its own beads. Each panel has its own scale.

**Figure 7.**
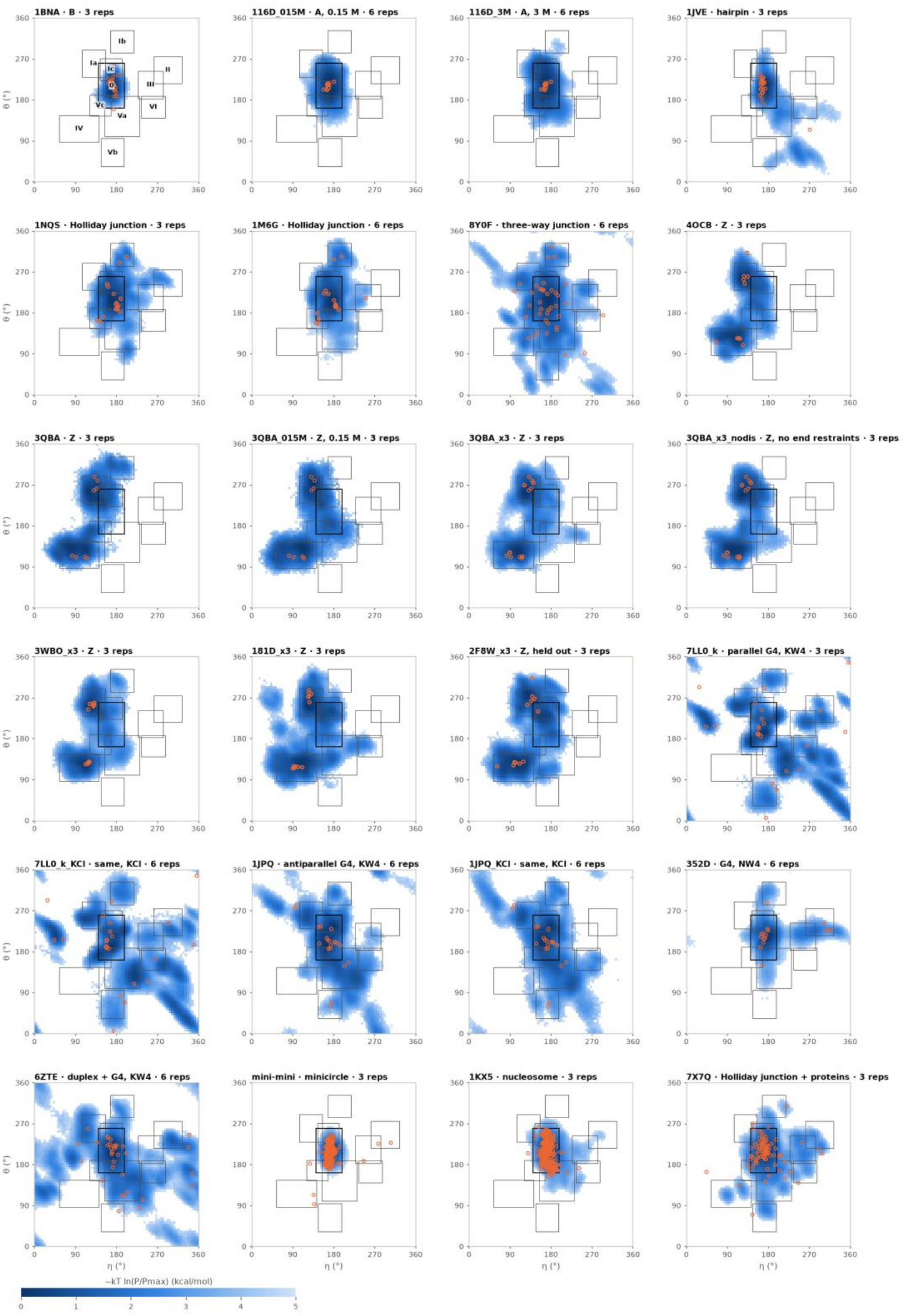
η/θ free-energy maps realized in the simulations (all replicas, 0–1000 ns), computed as −*k*_B_*T* ln(*P*/*P*_max_) for the nucleotides that carry a CMAP term; white, no samples or more than 5 kcal/mol. Rectangles are the basins of the experimental map of ref 44 (named in the first panel; the helical basin 0 in a thicker line) and orange circles the values of the experimental structure of each system. Labels as in Table 2; the time in the experimental basin and outside every cataloged basin is given in Table 3.

The backbone remains close to the experimental structures, with fractions that decrease as the structure departs from the B form. In the canonical systems (B- and A-DNA, the hairpin, the minicircle, and the nucleosome), the nucleotides spend 89–98% of the time in the η/θ basin of the experimental structure (Figure 7). Note that for A-DNA this includes the replicas that convert to B, since η/θ does not separate the two forms (Section 2.3). The fraction is 59–85% in the other noncanonical systems (the junctions, the aptamer, and the quadruplexes) and 66–86% in Z-DNA. Time spent outside every cataloged basin (Table 3) is about 2% or less in the canonical systems, 5–12% in Z-DNA, and up to 29% in the parallel quadruplex 7LL0, whose experimental structure itself has several nucleotides outside the catalog. The glycosidic orientation follows the same pattern: the fraction in the experimental φ/χ basin is 93% or higher in the canonical systems, the junctions, the parallel quadruplexes, and the complexes, 89.6 ± 4.1% in the aptamer, and 58–74% in the systems with *syn* or Z-type nucleotides (Z-DNA and the antiparallel quadruplex 1JPQ). The largest deviations, in both the backbone and the glycosidic orientation, thus occur in these last systems.

Native Watson–Crick pairs are formed 96 ± 1% of the time in B-DNA and 32–94% in the other systems, by a criterion that requires all the contacts of a pair to be within 4.5 Å simultaneously (we return to this point in Sections 3.9 and 3.12).

### 3.3. B-DNA and A-DNA

The Drew–Dickerson dodecamer remains a B-form duplex in the three replicas, with a core RMSD of 2.1 ± 0.0 Å that is stable after the first 100 ns (Figure 5). The η/θ map, whose effect in a polymer could not be anticipated from the model compound (Section 2.3), keeps the backbone in the helical basin of the crystal 95.7 ± 0.2% of the time. Interestingly, all frames of the last 300 ns are closer to the B than to the A reference (Table 4), although the η/θ target does not discriminate between A and B, whose difference lies mainly in the sugar pucker. This means that the preference for B arises from the rest of the model, namely base pairing, stacking, and electrostatics. The simulated duplex is somewhat more compact than the crystal: the end-to-end distance is 33.3 ± 1.7 Å against 36.8 Å, the twist is lower by 1.7 ± 0.3° or 3.6 ± 0.1°, depending on its definition, and the base pairs are more inclined (13.3 ± 1.4° against 7.5°). The grooves follow the same trend: the minor groove at the AATT tract is wider (4.5 ± 0.3 Å against 3.8 Å) and the major groove narrower (10.0 ± 0.6 Å against 10.6 Å). Part of the difference may also reflect the crystal reference, since B-DNA in solution is slightly underwound relative to many crystal structures. These deviations are of the size reported for the original SIRAH model (2.3 Å from the same crystal).^35^ Nevertheless, caution is needed with the twist deficit in applications where it accumulates, such as DNA supercoiling or the phasing of protein-binding sites along long duplexes.

**Table 4.** A- and B-Form Descriptors of the 116D and 1BNA Duplexes in the Last 300 ns*^a^*.

| **System (window)** | ***n*** | **RMSD to A (Å)** | **RMSD to B (Å)** | **Replicas in B** | **End-to-end (Å)** | **Internal WC pairs (%)** | **Twist (°)** | **Inclination (°)** |
|---|---|---|---|---|---|---|---|---|
| B reference (1BNA crystal) |  | 6.3 | 0.0 |  | 36.8 | 100 | 35.4 | 7.5 |
| A reference (116D crystal) |  | 0.0 | 6.3 |  | 28.8 | 100 | 31.6 | 14.6 |
| 1BNA, 0.15 M (700–1000 ns) | 3 | 5.2 ± 0.4 | 2.6 ± 0.2 | 3 of 3 | 33.3 ± 1.7 | 96 ± 1 | 31.8 ± 0.1 | 13.3 ± 1.4 |
| 116D, 0.15 M (700–1000 ns) | 6 | 4.3 ± 0.9 | 4.4 ± 1.1 | 3 of 6 | 32.7 ± 4.3 | 68 ± 11 | 29.7 ± 2.0 | 23.6 ± 8.1 |
| 116D, 0.15 M (1700–2000 ns) | 3 | 5.7 ± 1.5 | 3.6 ± 1.3 | 2 of 3 | 34.4 ± 3.9 | 76 ± 8 | 30.9 ± 1.6 | 19.6 ± 2.4 |
| 116D, 3 M (700–1000 ns) | 6 | 2.8 ± 0.3 | 6.2 ± 0.6 | 0 of 6 | 24.0 ± 2.4 | 57 ± 15 | 30.9 ± 1.2 | 27.0 ± 3.1 |

<sup>*a*</sup>*n*, number of replicas. RMSD of the core backbone beads (P and C4′) to the CG mappings of the 116D and 1BNA crystals; a frame is B-like when it is closer to the B reference, and a replica is in B when most of its frames in the window are B-like (fraction of B-like frames per replica: 1BNA 100, 100, and 100%; 116D at 0.15 M 0, 100, 91, 4, 0, and 98% in 700–1000 ns and 6, 100, and 100% in 1700–2000 ns for replicas 1–3; 116D at 3 M 0% in all replicas). End-to-end: C4′–C4′ distance between the first and last nucleotide of a strand. Mean ± standard deviation over replicas.

The A-DNA dodecamer 116D probes the opposite situation, a structure that is stable under dehydrating conditions but should not be stable in dilute aqueous solution. At 0.15 M NaCl, we observed that the duplex leaves the A form in five of six replicas within 1 μs, at 86, 57, 98, 81, and 216 ns, and three of them reach the B form (closer to the B than to the A reference, with an RMSD to B of 3.1–4.1 Å) after 182, 748, and 697 ns of the simulation (Table S7), and no replica returns to A. In the last 300 ns of the first microsecond three of the six replicas are in the B form (91–100% of B-like frames) and the other three are not (0–4%). Of the three replicas extended to 2 μs, two are in B in their last 300 ns (Table 4). The conversion is not concerted: A-like steps persist for long times inside a duplex that is otherwise B, and replicas that have left A can remain in intermediate states. The time scale of a CG model cannot be translated into real time. However, this picture (an activated, stochastic, and stepwise process) is in good qualitative agreement with the sequential mechanism proposed for the A→B transition from spectroscopy and atomistic simulation^87^ and with the activation barrier inferred from the kinetics of the B–A transition,^88,89^ and differs from the downhill conversion within a nanosecond seen in early atomistic simulations^90^ and from the 1.2 μs needed by the original SIRAH model in implicit solvent.^35^ The B state reached is imperfect, with 77–83% of the internal pairs formed. At 3 M NaCl none of the six replicas leaves the A form in 1 μs, but the duplex shortens (end-to-end distance of 24 Å against 28.8 Å in the crystal) and loses more than 40% of its pairs. High salt thus arrests the transition but does not preserve the crystal geometry. Although we are not aware of experimental data for this sequence under these conditions, A-DNA is generally stabilized by reduced water activity, as in ethanol solutions or fibers, rather than by high NaCl concentrations, so the arrest is unlikely to reflect the behavior of real DNA. A plausible origin is the stronger screening of phosphate–phosphate repulsion at high salt, which lowers the cost of the compact A geometry, where the phosphates of the two strands approach each other across the narrow major groove. That the target does not separate A from B (Section 2.3) is consistent with a model that can hold both forms and for which the balance between them is set by the environment and by the nonbonded terms.

### 3.4. Hairpin, Holliday Junctions, and an Aptamer

The 27-nucleotide hairpin 1JVE keeps its fold in the three replicas, with a core RMSD of 2.4 ± 0.1 Å in the first microsecond and 83 ± 4% of the native pairs formed. Extending the runs to 2 μs shows the limits of this stability: one replica drifts to 3.4 Å and the average fraction of pairs falls to 70%, the largest change among the systems extended. The two crystal forms of the four-way junction d(TCGGTACCGA)_4_ behave alike. The stacked-X architecture is maintained (Figure 6), with core RMSDs of 3.6 ± 0.1 and 3.8 ± 0.6 Å, 71–77% of the pairs formed, and 71–74% of the time in the experimental η/θ basins, lower than in the duplexes, as expected for a structure in which the strands exchange between helices and part of the backbone is noncanonical. The aptamer sgc8c (8Y0F) is the most demanding case. This single strand of 41 nucleotides folds into a three-way junction held by ten Watson–Crick pairs, two noncanonical pairs, and long-range tertiary contacts. Its structure was determined at 4 °C with 5 mM Mg^2+^, without which it does not fold.^68^ Under our conditions (0.15 M NaCl, 298 K, no Mg^2+^), we found that only 32 ± 11% of its Watson–Crick pairs are formed: those of the stems P1 and P3 are formed 19–66% of the time, whereas the two pairs of the short stem P2, closed by a single-nucleotide loop, never form. The η/θ agreement is also the lowest of the benchmark (59.5 ± 4.7%). Single-stranded regions and tertiary contacts are the least constrained by a parameterization based on pairwise edge contacts and local torsions. Nevertheless, the global fold is kept to within 4.4 ± 0.5 Å over 1 μs, which suggests that the model can already be used to study complex folded single strands such as aptamers, at least at the level of their overall architecture.

### 3.5. Z-DNA

The eight Z-DNA systems remain close to their crystal structures, with core RMSDs of 2.5–3.4 Å (Table 3), and in the dodecamer 4OCB 99 ± 1% of the base-pair steps are left-handed in the last 300 ns (Table 6). The η/θ distributions reproduce the two-basin pattern of the Z backbone, with guanines in Ia and cytosines in IV (Figure 7), and the nucleotides spend 66–86% of the time in their experimental basin. The agreement in φ/χ is lower (58–74%), and 51–76% of the native pairs are formed, with a large spread among replicas in the dodecamer 4OCB (65 ± 25%). The 18-base-pair constructs, which are simulated with restraints at their ends (Section 2.10), behave better than the hexamer and the dodecamer, in which a larger fraction of the nucleotides is close to an end. Caution should be taken with these figures, since they are not fully independent of the parameterization (the Z equilibrium angles were averaged over the crystals of 4OCB, 3WBO, and 181D). Three controls are informative. First, the held-out sequence d(CACGTG)_2_, which contributed no data to the Z parameters, was not used during development, and contains A·T pairs, gives values within the range of the other Z systems (3.4 ± 0.1 Å; 66.0 ± 4.6% and 73.7 ± 8.0% of the time in the η/θ and φ/χ basins), suggesting that the agreement in the other systems does not depend on their use during development. Second, removing the end restraints from the 3QBA (3QBA_x3_nodis) construct changes little in the first microsecond (2.9 ± 0.2 against 2.6 ± 0.1 Å; 72 ± 4% against 76 ± 8% of the pairs), although its RMSD keeps rising to 3.4 Å in the second microsecond. Third, the hexamer is as stable at 0.15 M as at 3 M, which follows from the assignment of Z nucleotides in the topology: the model maintains the Z form where it is assigned and does not reproduce its dependence on ionic strength. With these limitations in mind, we observed that ηθDNA maintains a left-handed duplex with most of its base pairs formed, something that the native SIRAH model does not achieve (Section 3.9). To our knowledge, no stable simulations of Z-DNA with explicit base pairing have been reported to date for other CG models at this resolution.

### 3.6. G-Quadruplexes

We found that the four quadruplexes keep their topology in all replicas (Table 5, Figure 6). The tetrads are the most stable part: the RMSD of their guanines is 1.5 ± 0.0 Å in the parallel quadruplex 7LL0, 1.7 ± 0.1 Å in the tetramolecular 352D, and 2.2–2.4 Å in the antiparallel 1JPQ and in the quadruplex–duplex junction 6ZTE. The channel cations at the inner sites stay in place throughout: three of the four K^+^ of 7LL0, the two of 6ZTE, and three of the four Na^+^ of 352D. The cations that leave are those at the outer sites, which are exposed to the solvent (in 1JPQ, 2.6 of the five K^+^ remain on average). Replacing the bulk NaCl by KCl has little effect on these quantities. Two limitations are apparent. First, the Hoogsteen contacts of the tetrads are longer than in the crystals, with median distances of 4.1–4.4 Å against 2.8–2.9 Å, so the tetrads are slightly expanded. Part of this difference is built into the model, since the Lennard-Jones minimum of these contacts lies at the sum of the bead radii (3.2–3.4 Å), and the remainder is consistent with the G·G Hoogsteen contacts being the weakest of the pairing terms (Section 2.6). Because these distances lie just below the 4.5 Å cutoff used for Watson–Crick pairs, the fraction of formed tetrad pairs (40–62%) depends strongly on the cutoff, so we report distances instead. Second, the loops and flanking nucleotides are more mobile than the core, and they account for most of the overall RMSD of 1JPQ (3.4 ± 0.4 Å) and 6ZTE (4.1 ± 0.5 Å). In 6ZTE, the duplex stem keeps 56 ± 12% of its pairs.

**Table 5.** G-Quadruplexes: Tetrads and Channel Cations over the First Microsecond*^a^*.

| **System** | **Replicas** | **Core RMSD (Å)** | **Tetrad RMSD (Å)** | **Hoogsteen distance, median (Å)** | **Cations in the channel** |
|---|---|---|---|---|---|
| 7LL0_k | 3 | 2.4 ± 0.2 | 1.5 ± 0.0 | 4.1 | 3.0 ± 0.0 of 4 K<sup>+</sup> |
| 7LL0_k_KCl | 6 | 2.9 ± 0.3 | 1.5 ± 0.2 | 4.1 | 3.0 ± 0.0 of 4 K<sup>+</sup> |
| 1JPQ | 6 | 3.4 ± 0.4 | 2.4 ± 0.1 | 4.3 | 2.6 ± 0.5 of 5 K<sup>+</sup> |
| 1JPQ_KCl | 6 | 3.4 ± 0.3 | 2.4 ± 0.4 | 4.4 | 2.7 ± 0.4 of 5 K<sup>+</sup> |
| 352D | 6 | 1.7 ± 0.1 | 1.7 ± 0.1 | 4.3 | 3.0 ± 0.1 of 4 Na<sup>+</sup> |
| 6ZTE | 6 | 4.1 ± 0.5 | 2.2 ± 0.1 | 4.2 | 2.0 ± 0.0 of 2 K<sup>+</sup> |

<sup>*a*</sup>Tetrad RMSD: guanines of the tetrads, fitted on themselves. Hoogsteen distance: N1–O6 and N2–N7 bead pairs of the tetrads (2.8–2.9 Å in the crystals). Cations in the channel: those with at least four O6 beads within 3.5 Å, among the ones initially in the channel.

Notably, and unlike the nucleotides of Z-DNA, the *syn* guanines of the antiparallel quadruplex receive no special assignment: they are held only by the φ/χ map and the tetrad contacts. The nucleotides of 1JPQ spend 69–71% of the time in their experimental φ/χ basin, against 95–99% in the all-*anti* parallel quadruplexes, the remaining time corresponding mostly to loop nucleotides, while the *syn* guanines of the tetrads remain *syn* 91–97% of the time, with occasional *syn*→*anti* flips of G9 and G21 in the outer tetrad. Taken together, these results suggest that ηθDNA is suitable to simulate G-quadruplexes, a class of structures outside the scope of the native SIRAH model: it preserves their topology, the tetrad core, the inner channel cations, and the *syn* guanines without specific assignment, while its main limitations, the slight expansion of the tetrads and the mobility of loops and flanking regions, do not compromise the overall fold.

### 3.7. Minicircle and Nucleoprotein Complexes

We finally tested the model on three larger systems, in contexts where DNA is bent or bound to proteins. In the 182-base-pair minicircle, a covalently closed duplex without free ends, the nucleotides stay in the helical basin 98.1 ± 0.1% of the time and 94 ± 0% of the pairs are formed, values close to those of the linear B-DNA dodecamer. The RMSD to the starting model grows to 5.6 ± 0.3 Å in the first microsecond and is still increasing at its end, which for a ring of this size reflects slow collective changes of its shape and not local damage. The ring bends uniformly: defining a kink as a bend of more than 30° between the helical axes of the five base pairs on either side of a pair (9.9° in a uniform circle), two replicas show no kinks, and in the third an A-rich region (pairs 76–80) develops in the second half a bend of up to 35°, with local opening of pairs 78 and 79 (formed 52% of the time, see Figure S1). The bend of the helical axis per base-pair step (Ax-bend, computed with Curves+^91^ on bases fitted to the CG beads) never exceeds 9°. In the nucleosome core particle, the 147 base pairs remain wrapped around the histone octamer in the three replicas, with a core RMSD of 3.3 ± 0.2 Å that is stable after the first 300 ns, 94.2 ± 0.8% of the time in the experimental η/θ basins, and 86 ± 2% of the pairs formed. About 61 ± 2% of the native protein–DNA contacts are present, and the C_α_ beads of the protein deviate by 5.4 ± 0.1 Å. For comparison, a deviation of 5.5–6.5 Å was reported for the phosphates of the same particle over 5 μs with the native SIRAH DNA model and a different engine and protocol.^39^ Under our protocol the native model gives the same phosphate deviation as ηθDNA (3.6–3.8 Å, see Table S8 and Figure S2), so the difference reflects the protocol and simulation length rather than the DNA model. In the complex of a Holliday junction with RuvA, the open, fourfold-symmetric junction held by the protein, a conformation unlike the stacked-X form of the free junction, is maintained (Figure 6) with a core RMSD of 4.0 ± 0.2 Å, while 81.2 ± 3.2% of the time is spent in the experimental η/θ basins and 51 ± 8% of the pairs are formed. It is worth noting that the reference of this system is a cryo-EM structure at 7 Å resolution, so part of the deviation may reflect the uncertainty of the model itself.

### 3.8. Convergence and Variability among Replicas

Independent replicas of the same system do not sample the same ensemble within a microsecond. In the second half of the trajectories, frames from different replicas are 2–5 Å apart (RMSD over core beads; 8.5 Å for the minicircle), whereas frames within a replica are 1–2 Å apart. Only 1BNA, 1JVE, and 7LL0_k shows similar distances between and within replicas. To decide between longer simulations and more replicas, we tested each observable of Table 3 in two ways: whether its running average still changed by more than the target precision in the last quarter of the trajectory, and whether the standard error over replicas exceeded that precision (0.2 Å for the RMSD, 2 percentage points for the basin fractions, and 5 for the pairs, see Figures S3 and S4). By this test, only 1BNA, 1NQS, and the nucleosome are converged at 1 μs with three replicas. Replicas can differ in structural detail while yielding the same averages, as in 1NQS and the nucleosome, or overlap structurally while some observables remain imprecise, as in 1JVE and 7LL0_k. For most systems, the dispersion among replicas is several times larger than the uncertainty within a replica, indicating that each trajectory remains trapped in its own region of conformational space. Consequently, extending a trajectory does not help, and more replicas are needed. We thus added three replicas for nine systems. As expected from the small number of initial replicas, the new ones often fell outside the range of the first three for at least one observable. Fortunately, they did not change the averages beyond their standard deviations (Table S9, and Table S10 for the 2 μs extensions). The practical consequence, which we state as a recommendation for users of the model, is that conclusions should be drawn from several independent replicas and reported with their dispersion, since a single trajectory cannot separate the behavior of the model from chance.

### 3.9. Comparison with the Native SIRAH DNA Model

Because ηθDNA is intended to complement the DNA model of SIRAH within the same force field, we compared both under identical conditions (Table 6). The outcome depends on the system.

**Table 6.**
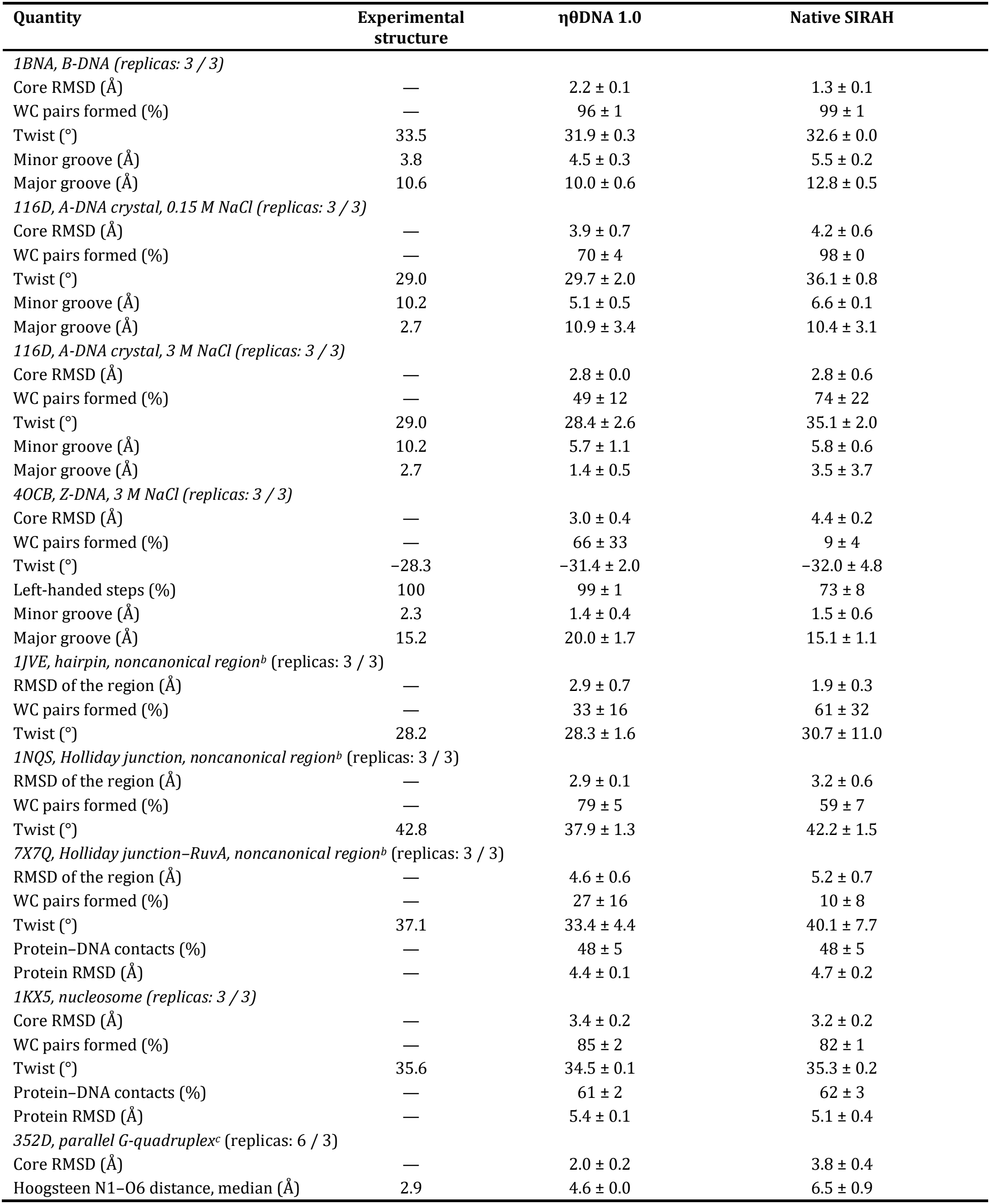
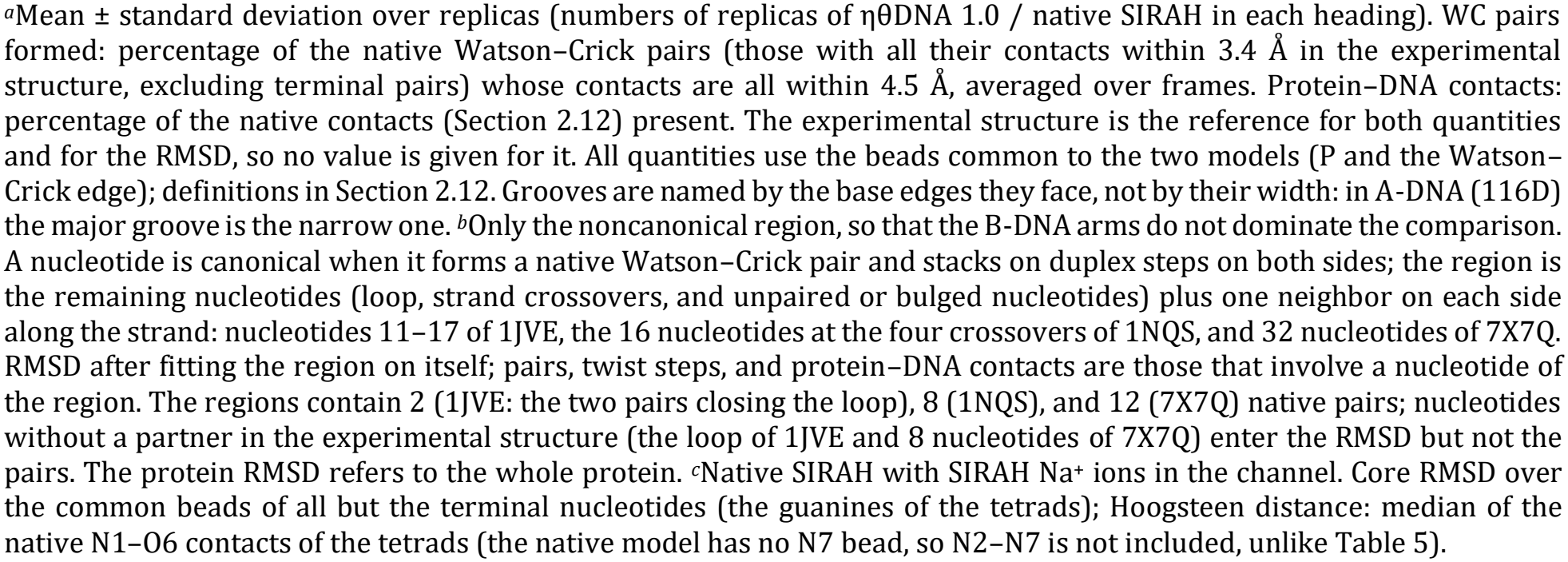
ηθDNA and the Native SIRAH DNA Model under the Same Protocol (700–1000 ns)*^a^*.

For canonical B-DNA, the native SIRAH model is closer to the crystal: the core RMSD of 1BNA is 1.3 ± 0.1 Å with SIRAH and 2.2 ± 0.1 Å with ηθDNA, and 99 ± 1% and 96 ± 1% of the pairs are formed, respectively. This is to be expected for a model whose bonded terms were built on the B form. Its grooves, however, are wider than in the crystal (5.5 ± 0.2 and 12.8 ± 0.5 Å against 3.8 and 10.6 Å), whereas ηθDNA is closer in both (4.5 ± 0.3 and 10.0 ± 0.6 Å). The native model also converts the A-form dodecamer to B in all three replicas, after 50 to more than 500 ns, keeping 98 ± <1% of the pairs, whereas ηθDNA converts more slowly and with a larger loss of pairs (70 ± 4% formed). However, the twist reached by SIRAH (36.1 ± 0.8°) exceeds the value it gives for 1BNA, indicating that the conversion overshoots toward its own B geometry. The same bias appears at 3 M NaCl. There, ηθDNA remains in the A form in all replicas, and so does SIRAH in two of three, but its third replica converts to B within 100 ns. The core RMSD from the A crystal is the same with both models (2.8 ± 0.0 and 2.8 ± 0.6 Å, the larger dispersion of SIRAH reflecting the replica that converted), and the fractions of formed pairs overlap within their dispersion (49 ± 12% with ηθDNA and 74 ± 22% with SIRAH). The twist, however, separates them: ηθDNA preserves that of the crystal (28.4 ± 2.6° against 29.0°), whereas SIRAH gives 35.1 ± 2.0°, a B-like value even in the replicas that remain classified as A. These results illustrate the trade-off between the two models. A parameterization centered on B-DNA reproduces the B form more accurately and drives the A→B transition efficiently, but it may also pull other conformations toward B, as anticipated in the original SIRAH work.^35^ The hairpin 1JVE is also better preserved by the native SIRAH model, globally (core RMSD of 2.0 Å with SIRAH and 2.6 Å with ηθDNA, with 94% and 83% of the pairs formed over the microsecond, respectively) and in its loop. In the noncanonical loop region of Table 6, the RMSD is 1.9 ± 0.3 Å with SIRAH and 2.9 ± 0.7 Å with ηθDNA, and the two closing pairs are formed 61 ± 32% and 33 ± 16% of the last 300 ns, respectively, although the large spread among replicas makes this last difference uncertain. This is consistent with the weak pairing of ηθDNA observed in other systems (Sections 3.3–3.5) and, hence, with the greater flexibility required to reach noncanonical conformations.

The situation reverses when the structure departs from the B form. In Z-DNA, the native SIRAH model retains a left-handed duplex in 73 ± 8% of the steps but loses the base pairs: 9 ± 4% are formed, against 66 ± 33% with ηθDNA, and the core RMSD is 4.4 ± 0.2 Å with SIRAH and 3.0 ± 0.4 Å with ηθDNA. Note that this comparison favors ηθDNA in part because its Z-type map variants are assigned from the input structure (Section 2.7), an option that has no equivalent in SIRAH. ηθDNA, in turn, stretches the Z duplex along its axis by about 20% (the phosphates span 48–50 Å, against 41 Å in the crystal and 36–40 Å with SIRAH, see Table S11) without increasing its radius. In the Holliday junctions, Table 6 compares only the region around the strand crossovers, where the structure departs from a B duplex. There, ηθDNA keeps more of the native pairs than SIRAH: 79 ± 5% against 59 ± 7% in the free junction, and 27 ± 16% against 10 ± 8% in the junction bound to RuvA, with similar RMSD of the region (2.9 ± 0.1 and 3.2 ± 0.6 Å in the free junction; 4.6 ± 0.6 and 5.2 ± 0.7 Å in the bound one), fraction of protein–DNA contacts, and protein deviation (Table 6). Over the whole junctions the difference is smaller (80% against 73% and 52% against 34%), because both models preserve the B-DNA arms equally well, as they do the DNA of the nucleosome.

The twist deficit observed for 1BNA (Section 3.3) appears in most right-handed systems that keep their starting form: in 1BNA, 1KX5, and the noncanonical regions of 1NQS and 7X7Q, the helical twist of ηθDNA is 1–5° lower than in the experimental structure, whereas in the noncanonical region of 1JVE it matches it (Table 6). SIRAH, due to its B-form fitting, is closer in four of the five systems.

G-quadruplexes and base pairs involving the Hoogsteen or sugar edges are outside the scope of the native SIRAH model. In 352D, with the native model the core RMSD over the common beads reaches 3.8 ± 0.4 Å in the last 300 ns, against 2.0 ± 0.2 Å with ηθDNA, and the tetrads open: the median Hoogsteen N1–O6 distance is 6.5 ± 0.9 Å, against 4.6 Å with ηθDNA and 2.9 Å in the crystal (Table 6). The computational cost of the two models is the same within 17% (Section 3.11), because it is dominated by the solvent.

In summary, in canonical duplexes both models reproduce the experimental structure, SIRAH slightly more closely. The advantage of ηθDNA appears in systems where noncanonical structure dominates: in Z-DNA, in the G-quadruplex, and at the four-way junctions it keeps more of the native base pairs and a lower RMSD than SIRAH.

### 3.10. Backmapping of Noncanonical Conformations

A CG trajectory is most useful when atomistic detail can be recovered from it. Because the beads sit on atomic positions, the bases, C4′, and P are placed without ambiguity, and the quality of a backmapped structure depends on the sugar and on the rest of the backbone. In Table 7 we compare the reconstruction with a single B-DNA template and with the four templates of Section 2.13, on the CG mappings of crystal structures that were not used to build the templates. For Z-DNA, the errors with the B template alone are large (45° in χ, more than 100° in α, and 96° in the sugar pseudorotation phase) and fall to 3–15° with the templates. For A-DNA, the sugar phase improves from 58° to 14°. For quadruplexes with *syn* guanines, χ and α improve by a factor of two to three, although the loops, whose conformations none of the templates covers, remain the least accurate part. Parallel quadruplexes, which are all-*anti*, are reconstructed equally well with either approach. The selection is made for each nucleotide in each frame, so that a trajectory in which nucleotides change conformation, such as the A→B transition, is backmapped consistently.

**Table 7.** Accuracy of the Backmapping with a Single B-DNA Template and with the Four Templates*^a^*.

| **Structure** | **χ (°)** | **α (°)** | **Sugar phase *P* (°)** |
|---|---|---|---|
| 137D, A-DNA | 16 → 6 | 19 → 22 | 58 → 14 |
| 3WBO (three copies), Z-DNA | 46 → 3 | 103 → 12 | 96 → 7 |
| 2F8W (three copies), Z-DNA | 45 → 7 | 122 → 15 | 97 → 13 |
| 1JRN, antiparallel G-quadruplex | 15 → 8 | 68 → 23 | 19 → 15 |
| 4DIH, thrombin-binding aptamer (G-quadruplex) | 20 → 11 | 82 → 40 | 36 → 37 |
| 1KF1 and 7LL0, parallel G-quadruplexes | within 4 | within 3 | within 6 |

<sup>*a*</sup>Mean absolute deviation from the crystal structure after reconstructing its CG mapping and minimizing (B template only → four templates). For the parallel quadruplexes, the difference between the two procedures. Structures from refs 71,73–75,92–94.

### 3.11. Computational Performance

On a single NVIDIA RTX 4090 GPU, ηθDNA runs at 13 μs/day for a solvated dodecamer (4,320 beads), 10–13 μs/day for systems of 25–41 nucleotides, 6.8 μs/day for the junction–RuvA complex (23,064 beads), 4.2 μs/day for the nucleosome (51,560 beads), and 1.6 μs/day for the minicircle (108,221 beads) (Table S12). On the same machines the native SIRAH model runs within 17% of these speeds, usually about 10% slower: the cost is dominated by the solvent. The complete benchmark, 111 μs, took about 290 GPU hours.

### 3.12. Limitations

Several limitations of the present version follow from the results above. (i) Z-DNA is supported through an assignment of the map variants made from the input structure. The model maintains and describes Z-DNA present at the start, but it cannot describe the B–Z transition or the salt dependence of the Z form. That would require a target able to favor the Z basins in a sequence- and environment-dependent way, which the current statistics of the PDB do not support. (ii) Base pairs are less persistent than in atomistic simulations, mainly outside the B form (23–49% of the internal pairs are open at any time in A-DNA, junctions, and Z-DNA, against 4% in B-DNA). The pairing well depths were set qualitatively and have not yet been calibrated against melting or hybridization data, something that we expect to do in version 2.0.^25,27,35^ Part of this difference reflects the reference itself, a static, mostly crystallographic structure, whereas in solution pairs at ends, loops, and junctions open transiently.^37^ (iii) The B duplex is slightly compact and undertwisted, and A and B forms are selected by the environment rather than by an internal degree of freedom, since the sugar is a single bead. (iv) The tetrads of G-quadruplexes are expanded by about 1.3 Å in their Hoogsteen distances, and the channel cations must be placed at the start, since those at the outer sites are not retained. (v) The model is parameterized for the explicit SIRAH solvent. In implicit solvent (generalized Born) the internal base pairs are lost, so the current 1.0 parameters should not be used with implicit solvent. (vi) Persistence length, torsional rigidity, and melting temperatures, as well as simulations with divalent cations or modified bases, remain to be evaluated.

## 4. CONCLUSIONS

We have presented ηθDNA, a coarse-grained model of DNA whose backbone is fitted to the experimental η–θ conformational map of DNA and not to a single helical form. Two correction maps per base, one on the backbone pseudotorsions and one that couples the glycosidic orientation to the backbone, replace the one-dimensional torsions of earlier models. Together with beads on the three edges of the bases, softened angles at the base–backbone junction, and dedicated cations for the channel of quadruplexes, they allowed us to simulate, with the SIRAH solvent and proteins, B-, A-, and Z-DNA, hairpins, junctions, G-quadruplexes of different topologies, circular DNA, and nucleoprotein complexes at several microseconds per day on one GPU. The parameterization strategy, a target built from structural databases minus the free-energy surface of the uncorrected model, is general, and by construction the model reproduces its target exactly in the isolated nucleotide.

The direct comparison with the native SIRAH DNA model clearly shows that the two are complementary. In canonical duplexes both reproduce the experimental structure, the native model slightly more closely. The advantage of ηθDNA appears where noncanonical structure dominates: it preserves the left-handed duplex and the base pairing of Z-DNA, the tetrads of the G-quadruplex, and the pairing at four-way junctions, and it gives access to motifs with *syn* nucleotides and Hoogsteen pairs that the native model cannot represent.

The benchmark also shows where the model needs work in the future: the persistence of base pairs, the geometry of the tetrads, and the description of the Z form without a prior assignment. Work in progress addresses the calibration of pairing and stacking against thermodynamic and mechanical data, and an implicit-solvent version for folding studies with enhanced sampling. The variability among replicas indicates that these assessments, for this or any other model, require several independent trajectories.

The model, a builder that produces ready-to-run systems from atomistic structures, a backmapping tool with templates for A, Z, and *syn* nucleotides, and a web application that performs the mapping and backmapping in the browser are freely available at https://www.danslab.xyz/apps/etathetadna/.

## SUPPORTING INFORMATION

The Supporting Information is available free of charge at https://www.github.com/MMBAI-Lab/eta-theta-DNA-public/bioRvix_v1.0.1/etathetaDNA_1.0.1_suppinfo_bioRxiv.pdf.

Bonded parameters, base-pairing and channel-cation Lennard-Jones pairs, and equilibrium angles of Z-assigned nucleotides; composition of the simulated systems; A→B transition of 116D per replica; comparison with the native SIRAH simulations of the nucleosome core particle; convergence tests, additional replicas, and 2 μs extensions; axial stretching of the Z-DNA duplexes; computational performance.

## DATA AND SOFTWARE AVAILABILITY

The parameters of ηθDNA 1.0, the builder, and the backmapping tool are available at https://www.github.com/MMBAI-Lab/eta-theta-DNA-public and deposited at Zenodo with DOI: 10.5281/zenodo.25112701, and the web application at https://www.danslab.xyz/apps/etathetadna/. The input structures, topologies, and input files of the 24 benchmark systems, the correction maps and the umbrella-sampling data from which they were derived, the analysis scripts, and the trajectories are available upon request. The simulations were run with AMBER 24 and 22 (https://www.ambermd.org) and the SIRAH force field version 2.3 (http://www.sirahff.com), which are distributed by their developers.

## ACKNOWLEDGMENTS

The authors acknowledge ANII (doctoral fellowship of G.d.R.), PEDECIBA (Programa de Desarrollo de la Ciencias Básicas – UdelaR, Uruguay), CSIC (Comisión Sectorial de Investigación Científica – UdelaR, Uruguay; grant number 22520220100376UD to P.D.D.).

