## Supplementary Information for "ηθDNA: A Coarse-Grained Model for Simulating Canonical and Noncanonical DNA Compatible with the SIRAH Force Field"

*Corresponding author. E-mail: pablo.dans@unorte.edu.uy


### CONTENTS


**Sections**

S1. Bonded parameters (Tables S1–S3) ... S3
S2. Base-pairing and channel-cation Lennard-Jones pairs (Table S4) ... S3
S3. Equilibrium angles of Z-assigned nucleotides (Table S5) ... S3
S4. Composition of the simulated systems (Table S6) ... S3
S5. A→B transition of 116D per replica (Table S7) ... S4
S6. Minicircle: base-pair opening and axis bending (Figure S1) ... S4
S7. Nucleosome core particle: comparison with the native SIRAH simulations of Brandner et al. (Table S8, Figure S2) ... S4
S8. Convergence: additional replicas and 2 μs extensions (Figures S3–S4, Tables S9–S10) ... S6
S9. Axial stretching of the Z-DNA duplexes (Table S11) ... S6
S10. Computational performance (Table S12) ... S6

**Tables**

Table S1. Bonds ... S7
Table S2. Angles ... S8
Table S3. Torsions with Nonzero Force Constant ... S9
Table S4. Bead Pairs with Specific Lennard-Jones Parameters ... S10
Table S5. Equilibrium Angles of Z-Assigned Guanines and Cytosines ... S11
Table S6. Composition of the Simulated Systems ... S12
Table S7. Departure from the A Form and Arrival at the B Form in Each Replica of 116D ... S13

Table S8. Nucleosome Core Particle (1KX5): Native SIRAH Simulation of Brandner et al. and the Two DNA Models under Our Protocol ... S14

Table S9. Effect of Three Additional Replicas (0–1000 ns) ... S15

Table S10. Extension of Replicas 1–3 to 2 μs ... S16

Table S11. Axial Extension and Radius of the Phosphates in Z-DNA (700–1000 ns) ... S17

Table S12. Production Speed (μs/day) ... S18

**Figures**

Figure S1. Watson–Crick pairs and axis bending of the minicircle ... S19

Figure S2. Nucleosome core particle (1KX5) with ηθDNA 1.0 and the native SIRAH DNA model ... S20

Figure S3. Convergence of the core RMSD for the 24 systems ... S21

Figure S4. Convergence of the fraction of native base pairs formed ... S22

**References** ... S23

### S1. BONDED PARAMETERS

Tables S1–S3 list the bonded terms of ηθDNA 1.0 as they appear in the AMBER topologies built for the benchmark (read from the topologies of 1BNA, 7LL0, and 1NQS, which together contain every bonded term of the four bases). Terms are identified by bead names (Table 1 of the main text). Beads of the neighboring nucleotide carry the offset of their residue as a subscript ($P_{+1}$ is the phosphate of the 3′ neighbor, $C4'_{-1}$ the C4′ bead of the 5′ neighbor) and are the same for any base. Terminal nucleotides use the same parameters, without the terms that involve the missing beads. Note that the torsions around the P–C4′ and C4′–N bonds that are not listed are zero, since their energy comes from the η/θ and φ/χ correction maps, whose numerical grids are distributed with the parameter files at https://www.github.com/MMBAI-Lab/eta-theta-DNA-public. Equilibrium values of the six junction angles that change in Z-assigned nucleotides are given in Table S5.

### S2. BASE-PAIRING AND CHANNEL-CATION LENNARD-JONES PAIRS

The pairs of Table S4 replace the Lorentz–Berthelot combination of the bead parameters. They are defined in the parameter files as LJEDIT records, in which tleap combines the per-type values as $R_{ij} = R_i + R_j$ and $\varepsilon_{ij} = (\varepsilon_i \varepsilon_j)^{1/2}$. The table gives the combined values, which we checked against the Lennard-Jones coefficients of the topologies of the benchmark (last column). Every other pair, including all interactions with SIRAH water, bulk ions, and proteins, uses the SIRAH parameters.

### S3. EQUILIBRIUM ANGLES OF Z-ASSIGNED NUCLEOTIDES

Nucleotides assigned to the Z form when the topology is built (Section 2.7 of the main text) receive the equilibrium values of Table S5 for six angles each, while force constants are unchanged. The Z values are the averages over the fully Z nucleotides of the CG-mapped crystal structures 4OCB, 3WBO, and 181D. The $C4'_{-1}$–P–C4′ angle belongs to the nucleotide that contains P, so it takes the guanine value in CpG steps and the cytosine value in GpC steps.

### S4. COMPOSITION OF THE SIMULATED SYSTEMS

Table S6 lists the composition of each simulated system (nucleotides, DNA and protein beads, water molecules, ions, and box size).

### S5. A→B TRANSITION OF 116D PER REPLICA

For each replica of 116D, Table S7 gives the time at which the duplex leaves the A form and the time at which it reaches the B form, from the RMSD of the P and C4′ beads of the core to the A (116D crystal) and B (1BNA crystal) references, as in Section 3.3 of the main text. A replica leaves A when the running mean (100 frames, 10 ns) of the RMSD to A exceeds 3 Å and stays above it for at least 50 ns, and it reaches B when the running mean of the RMSD to B falls below that of the RMSD to A for at least 50 ns. RMSD values are averages over 700–1000 ns.

### S6. MINICIRCLE: BASE-PAIR OPENING AND AXIS BENDING

Figure S1 shows which Watson–Crick pairs of the 182-base-pair minicircle are open along the three 1 μs replicas (Section 3.7 of the main text), together with the bending of the helical axis. About 6% of the pairs are open at any time, mostly isolated pairs that open for tens to hundreds of nanoseconds and close again, at different positions in each replica. Pair 137 opens in all three replicas. The A-rich region of pairs 72–80 opens in the second half of replicas 2 and 3 (pairs formed 68% and 78% of the time in 500–1000 ns, against 94% in replica 1). In replica 3 it is the site of the only bend above 30° (up to 35°), and in replica 2 its mean bend rises to 15°, against 11° in the rest of the ring. The right panels give the bend of the helical axis per base-pair step (Ax-bend) computed with Curves+[1] on standard bases fitted to the CG beads, with the closed-axis option. It averages 2.5° per step, against 1.98° for a uniform circle, and never exceeds 9° in any frame. Interestingly, bending and opening are largely independent. The steps with the largest mean Ax-bend (5–6°) include regions that bend while their pairs remain formed (steps 104–109 in replicas 1 and 2, 166–168 in replicas 2 and 3) and regions that bend and open (steps 79–82 in replica 3 and 132–134, next to pair 137, in replicas 2 and 3). The correlation between the two profiles is 0.05, 0.24, and 0.43 in replicas 1–3.

### S7. NUCLEOSOME CORE PARTICLE: COMPARISON WITH THE NATIVE SIRAH SIMULATIONS OF BRANDNER ET AL.

Brandner et al. simulated the nucleosome core particle of PDB 1KX5 for 5 μs with the native SIRAH DNA model and their protein–DNA extension of SIRAH.[2] We applied their analyses of the particle to the three 1 μs replicas of ηθDNA 1.0 and to the three replicas of the native SIRAH

DNA model run with our protocol (main text, Section 2.11), so that the comparison separates the effect of the DNA model from that of the protocol (Table S8, Figure S2).

The quantities follow their definitions as closely as the two models allow. Histone tails were taken from the helix records of 1KX5 (H3 1–43, H4 1–23, H2A 1–15 and 123–128, H2B 1–33). RMSDs are computed against the crystal structure mapped to each model, on all phosphate beads and on the backbone beads of the histones without tails. The protein–DNA interface is $\mathrm{SASA}_{\mathrm{DNA}} + \mathrm{SASA}_{\mathrm{protein}} - \mathrm{SASA}_{\mathrm{complex}}$ without the tails, computed with a 2.1 Å probe and bead radii equal to $R_{\mathrm{min}}/2$, and normalized to the crystal value of each model. Because the two models have different beads, only this ratio is compared. An arginine or lysine is in contact with DNA when its backbone bead is within 7 Å of a DNA bead. A base pair has its minor groove occupied when the tip bead of an arginine or lysine is within 8 Å of a phosphate of each strand in the minor-groove window of that pair (phosphates $i+1$ to $i+3$ on the strand of $i$ and $j$ to $j+3$ on the partner strand). In the crystal, 80 arginines and lysines contact the DNA, 27 of them reach the minor groove (13 from the tails), and 63 base pairs have their minor groove occupied. Base pairs are numbered along strand 1 (1–147, dyad at 74).

The DNA–histone interface is preserved in both DNA models, without unwrapping in any replica. The fraction of the crystal arginine contacts that persist is 90% with ηθDNA and 82% with the native model (lysines, 92% and 89%), and both keep about 22 of the 27 minor-groove anchors of the crystal with an occupancy above 60%, against the 19 reported by Brandner et al.

The deviations are smaller than those reported by Brandner et al. in both models: 3.6–3.8 Å for the phosphates against 5.5–6.5 Å, and 3.5–4.0 Å for the histones against 5.1 Å. Because the native model run with our protocol gives the same reduction, the difference reflects the protocol and simulation length (1 μs per replica here, 5 μs there; AMBER with the Monte Carlo barostat here, GROMACS there) rather than the DNA model. Note that the phosphate RMSD is still rising slowly at the end of our replicas (Figure S2A). The interface behaves differently: it decreases by about 5% in their simulation and increases by 9–14% in ours, mostly because lysines of the histone tails adsorb on the DNA (the number of arginines and lysines in contact grows to 1.28 and 1.12 times the crystal count).

### S8. CONVERGENCE: ADDITIONAL REPLICAS AND 2 μs EXTENSIONS

Figures S3 and S4 show the running averages on which the convergence test of Section 3.8 of the main text is based: for each time $t$, the mean of the observable over $[t/2, t]$, per replica and averaged over replicas. An observable is flagged L (longer runs needed) when this average changes by more than half the target precision $\varepsilon$ in the last quarter of the trajectory, and R (more replicas needed) when the standard error over replicas exceeds $\varepsilon$, where $n^*$ is the number of replicas that would bring the standard error to $\varepsilon$. The target precisions are 0.2 Å for the RMSD, 2 percentage points for the basin fractions, and 5 for the base pairs. Note that with 3–6 replicas the standard deviation between replicas is itself uncertain (with three replicas the 95% interval spans about 0.5–6 times the estimate), so $n^*$ is only a guide. Table S9 reports the effect of the three additional replicas, and Table S10 that of extending replicas 1–3 to 2 μs.

### S9. AXIAL STRETCHING OF THE Z-DNA DUPLEXES

Table S11 compares the extension of the phosphates along the helical axis and their mean distance from it (radius) with those of the input structure, the crystal mapped to the CG model, for the Z-DNA systems and for the B-DNA dodecamer as a control (Section 3.9 of the main text).

### S10. COMPUTATIONAL PERFORMANCE

Table S12 gives the production speed of every system on the three GPUs used, as the median over 100 ns chunks (time step 20 fs, AMBER pmemd.cuda): GPUs 1 and 2 are NVIDIA RTX 4090 cards in two workstations, and GPU 3 is an RTX 4080 SUPER. Over the 12 system–GPU combinations in which both DNA models ran, the native SIRAH model was in median 9% slower than ηθDNA 1.0.

**Table S1.** Bonds[a]

| **Bond** | **$k_b$ (kcal mol$^{-1}$ Å$^{-2}$)** | **$r_0$ (Å)** |
| --- | --- | --- |
| *Adenine* | | |
| C4A–N9A | 50 | 3.50 |
| C4A–PA | 50 | 3.90 |
| N1A–N3A | 50 | 2.40 |
| N1A–N6A | 50 | 2.30 |
| N3A–N9A | 50 | 2.40 |
| N6A–N7A | 50 | 3.10 |
| N7A–N9A | 50 | 2.20 |
| C4A–$P_{+1}$ | 50 | 3.90 |
| *Cytosine* | | |
| C4C–N1C | 50 | 3.50 |
| C4C–PC | 50 | 3.90 |
| C5C–N1C | 50 | 2.40 |
| C5C–N4C | 50 | 2.40 |
| N1C–O2C | 50 | 2.30 |
| N3C–N4C | 50 | 2.30 |
| N3C–O2C | 50 | 2.30 |
| C4C–$P_{+1}$ | 50 | 3.90 |
| *Guanine* | | |
| C4G–N9G | 50 | 3.50 |
| C4G–PG | 50 | 3.90 |
| N1G–N2G | 50 | 2.30 |
| N1G–O6G | 50 | 2.30 |
| N2G–N3G | 50 | 2.30 |
| N3G–N9G | 50 | 2.40 |
| N7G–N9G | 50 | 2.40 |
| N7G–O6G | 50 | 3.10 |
| C4G–$P_{+1}$ | 50 | 3.90 |
| *Thymine* | | |
| C4T–N1T | 50 | 3.50 |
| C4T–PT | 50 | 3.90 |
| C7T–N1T | 50 | 3.80 |
| C7T–O4T | 50 | 2.90 |
| N1T–O2T | 50 | 2.30 |
| N3T–O2T | 50 | 2.30 |
| N3T–O4T | 50 | 2.30 |
| C4T–$P_{+1}$ | 50 | 3.90 |

[a]Harmonic term $k_b(r - r_0)^2$ (eq 2 of the main text, AMBER convention without the factor 1/2).

**Table S2.** Angles[a]

| Angle | $k_a$ (kcal $mol^{-1}$ $rad^{-2}$) | $\alpha_0$ (deg) |
| --- | --- | --- |
| *Adenine* | | |
| C4A–N9A–N3A | 20 | 119.4 |
| C4A–N9A–N7A | 20 | 132.0 |
| N1A–N3A–N9A | 70 | 112.0 |
| N1A–N6A–N7A | 70 | 85.3 |
| N3A–N1A–N6A | 70 | 124.0 |
| N3A–N9A–N7A | 70 | 99.5 |
| N6A–N7A–N9A | 70 | 119.2 |
| N9A–C4A–PA | 20 | 94.5 |
| C4A–PA–$C4'_{-1}$ | 20 | 95.0 |
| N9A–C4A–$P_{+1}$ | 20 | 86.8[b] |
| $P_{+1}$–C4A–PA | 70 | 113.0 |
| *Cytosine* | | |
| C4C–N1C–C5C | 20 | 103.7 |
| C4C–N1C–O2C | 20 | 110.0 |
| C5C–N1C–O2C | 70 | 120.4 |
| C5C–N4C–N3C | 70 | 62.3 |
| N1C–C4C–PC | 20 | 88.0 |
| N1C–C5C–N4C | 70 | 116.0 |
| N1C–O2C–N3C | 70 | 62.8 |
| N4C–N3C–O2C | 70 | 178.9 |
| C4C–PC–$C4'_{-1}$ | 20 | 95.0 |
| N1C–C4C–$P_{+1}$ | 20 | 86.8[b] |
| $P_{+1}$–C4C–PC | 70 | 113.0 |
| *Guanine* | | |
| C4G–N9G–N3G | 5 | 118.3 |
| C4G–N9G–N7G | 5 | 132.0 |
| N1G–N2G–N3G | 70 | 62.0 |
| N1G–O6G–N7G | 70 | 85.5 |
| N2G–N1G–O6G | 70 | 175.5 |
| N2G–N3G–N9G | 70 | 169.0 |
| N3G–N9G–N7G | 70 | 100.4 |
| N9G–C4G–PG | 10 | 89.0 |
| N9G–N7G–O6G | 70 | 117.7 |
| C4G–PG–$C4'_{-1}$ | 20 | 95.0 |
| N9G–C4G–$P_{+1}$ | 10 | 86.8 |
| $P_{+1}$–C4G–PG | 70 | 113.0 |
| *Thymine* | | |
| C4T–N1T–C7T | 20 | 111.3 |
| C4T–N1T–O2T | 20 | 111.3 |
| C7T–N1T–O2T | 70 | 130.7 |
| C7T–O4T–N3T | 70 | 92.7 |
| N1T–C4T–PT | 20 | 88.8 |
| N1T–C7T–O4T | 70 | 72.5 |
| N1T–O2T–N3T | 70 | 61.6 |
| O2T–N3T–O4T | 70 | 178.6 |
| C4T–PT–$C4'_{-1}$ | 20 | 95.0 |
| N1T–C4T–$P_{+1}$ | 20 | 86.8[b] |
| $P_{+1}$–C4T–PT | 70 | 113.0 |

[a]Harmonic term $k_a(\alpha - \alpha_0)^2$. Angles with $k_a = 20$ (5 and 10 for guanine) are the base–backbone junction angles of Section 2.5 of the main text. [b]AMBER assigns angle parameters by atom type, and in a step between two nucleotides of the same base the N–C4′–$P_{+1}$ angle of the first nucleotide receives the equilibrium value of its own N–C4′–P angle when the first nucleotide is of the canonical, not the repeat, type (Section 2.1 of the main text): 94.5° (adenine), 88.0° (cytosine), 88.8° (thymine), with the same force constant. Guanine is not affected.

**Table S3.** Torsions with Nonzero Force Constant[a]

| Torsion | Type | $k_t$ (kcal mol$^{-1}$) | $n$ | $\gamma$ (deg) |
|---|---|---|---|---|
| *Adenine* | | | | |
| C4A–N9A–N3A–N1A | proper | 5 | 5 | 210 |
| C4A–N9A–N7A–N6A | proper | 5 | 5 | -185 |
| N1A–N3A–N9A–N7A | proper | 5 | 2 | 180 |
| N3A–N1A–N6A–N7A | proper | 5 | 2 | 180 |
| N3A–N9A–N7A–N6A | proper | 5 | 2 | 180 |
| N3A–N9A–C4A–$P_{+1}$ | proper | 10 | 2 | -16 |
| N7A–N9A–C4A–$P_{+1}$ | proper | 10 | 2 | -100 |
| $P_{+1}$–C4A–N9A–PA | improper | 4 | 1 | 60 |
| *Cytosine* | | | | |
| C4C–N1C–C5C–N4C | proper | 5 | 5 | -210 |
| C4C–N1C–O2C–N3C | proper | 5 | 5 | 210 |
| C5C–N1C–O2C–N3C | proper | 5 | 2 | 180 |
| N4C–C5C–N1C–O2C | proper | 5 | 2 | 180 |
| C5C–N1C–C4C–$P_{+1}$ | proper | 10 | 2 | -100 |
| O2C–N1C–C4C–$P_{+1}$ | proper | 10 | 2 | -16 |
| $P_{+1}$–C4C–N1C–PC | improper | 4 | 1 | 60 |
| *Guanine* | | | | |
| C4G–N9G–N3G–N2G | proper | 5 | 5 | 215 |
| C4G–N9G–N7G–O6G | proper | 5 | 5 | -185 |
| N2G–N3G–N9G–N7G | proper | 5 | 2 | 180 |
| N3G–N9G–N7G–O6G | proper | 5 | 2 | 180 |
| N3G–N9G–C4G–$P_{+1}$ | proper | 10 | 2 | -16 |
| N7G–N9G–C4G–$P_{+1}$ | proper | 10 | 2 | -100 |
| $P_{+1}$–C4G–N9G–PG | improper | 4 | 1 | 60 |
| *Thymine* | | | | |
| C4T–N1T–C7T–O4T | proper | 5 | 5 | -210 |
| C4T–N1T–O2T–N3T | proper | 5 | 5 | 210 |
| C7T–N1T–O2T–N3T | proper | 5 | 2 | 180 |
| O2T–N1T–C7T–O4T | proper | 5 | 2 | 180 |
| C7T–N1T–C4T–$P_{+1}$ | proper | 10 | 2 | -100 |
| O2T–N1T–C4T–$P_{+1}$ | proper | 10 | 2 | -16 |
| $P_{+1}$–C4T–N1T–PT | improper | 4 | 1 | 60 |

[a] Cosine term $k_t[1 + \cos(n\tau - \gamma)]$. Torsions within the base keep the ring of beads planar. The improper torsion P–N–C4′–$P_{+1}$ (written with C4′ as the third atom, as in AMBER) and the two base–N–C4′–$P_{+1}$ torsions are the junction terms (ii) and (iii) of Section 2.5 of the main text; the latter are omitted in Z-assigned nucleotides.

**Table S4.** Bead Pairs with Specific Lennard-Jones Parameters[a]

| Pair (beads) | Types | $R_{ij}$ (Å) | $\varepsilon_{ij}$ (kcal/mol) | Checked in |
| --- | --- | --- | --- | --- |
| *Watson–Crick C–G* | | | | |
| N4(C)–O6(G) | S4–J6 | 3.23 | 0.975 | 6ZTE |
| N3(C)–N1(G) | S3–J1 | 3.40 | 0.975 | 6ZTE |
| O2(C)–N2(G) | S2–J2 | 3.23 | 0.975 | 6ZTE |
| *Watson–Crick A–T* | | | | |
| N6(A)–O4(T) | D6–M4 | 3.23 | 0.866 | 6ZTE |
| N1(A)–N3(T) | D1–M3 | 3.40 | 0.866 | 6ZTE |
| *Watson–Crick G–T* | | | | |
| O6(G)–N3(T) | J6–M3 | 3.23 | 0.775 | 352D |
| N1(G)–O2(T) | J1–M2 | 3.23 | 0.775 | 352D |
| *Sugar-edge G–A* | | | | |
| N2(G)–N3(A) | J2–D3 | 3.40 | 0.707 | 6ZTE |
| *Sugar-edge A–A* | | | | |
| N3(A)–N3(A) | D3–D3 | 3.40 | 0.671 | 6ZTE |
| *Hoogsteen G–G* | | | | |
| N1(G)–O6(G) | J1–J6 | 3.23 | 0.671 | 352D |
| N2(G)–N7(G) | J2–J7 | 3.40 | 0.671 | 352D |
| *Hoogsteen A–T* | | | | |
| N6(A)–C7(T) | D6–M7 | 3.20 | 0.837 | 6ZTE |
| N6(A)–O4(T) | D7–M3 | 3.40 | 0.837 | 6ZTE |
| *Channel cation* | | | | |
| $K^+$ (channel)–O6(G) | KW4–J6 | 2.80 | 0.303 | 6ZTE |
| $K^+$ (channel)–N1(G) | KW4–J1 | 3.45 | 0.214 | 6ZTE |
| $K^+$ (channel)–O2(T) | KW4–M2 | 2.80 | 0.256 | 6ZTE |
| $K^+$ (channel)–N3(T) | KW4–M3 | 3.45 | 0.181 | 6ZTE |
| $K^+$ (channel)–$K^+$ (channel) | KW4–KW4 | 3.49 | 0.131 | 6ZTE |
| $Na^+$ (channel)–O6(G) | NW4–J6 | 2.50 | 0.303 | 352D |
| $Na^+$ (channel)–N1(G) | NW4–J1 | 3.15 | 0.214 | 352D |
| $Na^+$ (channel)–O2(T) | NW4–M2 | 2.98 | 0.256 | 352D |
| $Na^+$ (channel)–N3(T) | NW4–M3 | 3.15 | 0.181 | 352D |
| $Na^+$ (channel)–$Na^+$ (channel) | NW4–NW4 | 2.90 | 0.131 | 352D |
| $K^+$ (channel)–$Na^+$ (channel) | KW4–NW4 | 3.20 | 0.131 | —[b] |

[a]Pair potential $\varepsilon_{ij}[(R_{ij}/r)^{12} - 2(R_{ij}/r)^6]$ (eq 4 of the main text). KW4 and NW4 are the channel $K^+$ and $Na^+$ of Section 2.8 of the main text; their well depths toward the base beads are those of the SIRAH $K^+$ and $Na^+$ beads. [b]No benchmark system contains both channel cations.

**Table S5.** Equilibrium Angles of Z-Assigned Guanines and Cytosines

| Angle | $k_a$ (kcal mol$^{-1}$ rad$^{-2}$) | Standard $\alpha_0$ (deg) | Z $\alpha_0$ (deg) | Change (deg) |
| --- | --- | --- | --- | --- |
| *Guanine* | | | | |
| $C4'_{-1}$–P–C4′ (CpG step) | 20 | 95.0 | 69.6 | −25.4 |
| P–C4′–N | 10 | 89.0 | 110.6 | +21.6 |
| N–C4′–$P_{+1}$ | 10 | 86.8 | 113.2 | +26.4 |
| P–C4′–$P_{+1}$ | 70 | 113.0 | 116.9 | +3.9 |
| C4′–N9–N3 | 5 | 118.3 | 73.1 | −45.2 |
| C4′–N9–N7 | 5 | 132.0 | 158.9 | +26.9 |
| *Cytosine* | | | | |
| $C4'_{-1}$–P–C4′ (GpC step) | 20 | 95.0 | 127.8 | +32.8 |
| P–C4′–N | 20 | 88.0 | 95.4 | +7.4 |
| N–C4′–$P_{+1}$ | 20 | 86.8 | 116.4 | +29.6 |
| P–C4′–$P_{+1}$ | 70 | 113.0 | 105.5 | −7.5 |
| C4′–N1–C5 | 20 | 103.7 | 122.9 | +19.2 |
| C4′–N1–O2 | 20 | 110.0 | 116.8 | +6.8 |

**Table S6.** Composition of the Simulated Systems[a]

| System | nt | DNA beads | Protein beads | WT4 | Bulk ions | Channel cations | Total beads | Box (Å)[b] |
| --- | --- | --- | --- | --- | --- | --- | --- | --- |
| 1BNA | 24 | 174 | — | 1,016 | 52 $Na^+$, 30 $Cl^-$ | — | 4,320 | 82.6 |
| 116D_015M | 24 | 174 | — | 1,011 | 52 $Na^+$, 30 $Cl^-$ | — | 4,300 | 82.4 |
| 116D_3M | 24 | 174 | — | 493 | 311 $Na^+$, 289 $Cl^-$ | — | 2,746 | 82.4 |
| 1JVE | 27 | 192 | — | 1,106 | 59 $Na^+$, 33 $Cl^-$ | — | 4,708 | 86.0 |
| 1NQS | 40 | 288 | — | 1,099 | 68 $Na^+$, 32 $Cl^-$ | — | 4,784 | 86.7 |
| 1M6G | 40 | 288 | — | 1,120 | 69 $Na^+$, 33 $Cl^-$ | — | 4,870 | 86.9 |
| 8Y0F | 41 | 297 | — | 1,651 | 89 $Na^+$, 49 $Cl^-$ | — | 7,039 | 97.6 |
| 4OCB | 24 | 178 | — | 565 | 355 $Na^+$, 333 $Cl^-$ | — | 3,126 | 86.8 |
| 3QBA | 12 | 88 | — | 268 | 168 $Na^+$, 158 $Cl^-$ | — | 1,486 | 67.9 |
| 3QBA_015M | 12 | 88 | — | 552 | 26 $Na^+$, 16 $Cl^-$ | — | 2,338 | 67.9 |
| 3QBA_x3 | 36 | 268 | — | 925 | 579 $Na^+$, 545 $Cl^-$ | — | 5,092 | 101.6 |
| 3QBA_x3_nodis | 36 | 268 | — | 925 | 579 $Na^+$, 545 $Cl^-$ | — | 5,092 | 101.6 |
| 181D_x3 | 36 | 265 | — | 925 | 579 $Na^+$, 545 $Cl^-$ | — | 5,089 | 101.6 |
| 3WBO_x3 | 36 | 268 | — | 925 | 578 $Na^+$, 544 $Cl^-$ | — | 5,090 | 101.4 |
| 2F8W_x3 | 36 | 262 | — | 926 | 578 $Na^+$, 544 $Cl^-$ | — | 5,088 | 101.4 |
| 7LL0_k | 25 | 190 | — | 816 | 44 $Na^+$, 24 $Cl^-$ | 4 | 3,526 | 77.5 |
| 7LL0_k_KCl | 25 | 190 | — | 816 | 44 $K^+$, 24 $Cl^-$ | 4 | 3,526 | 77.5 |
| 1JPQ | 24 | 182 | — | 558 | 33 $Na^+$, 16 $Cl^-$ | 5 | 2,468 | 69.6 |
| 1JPQ_KCl | 24 | 182 | — | 558 | 33 $K^+$, 16 $Cl^-$ | 5 | 2,468 | 69.6 |
| 352D | 24 | 180 | — | 834 | 41 $Na^+$, 25 $Cl^-$ | 4 | 3,586 | 78.0 |
| 6ZTE | 36 | 268 | — | 1,410 | 74 $Na^+$, 41 $Cl^-$ | 2 | 6,025 | 92.0 |
| 1KX5 | 294 | 2116 | 4656 | 10,999 | 468 $Na^+$, 324 $Cl^-$ | — | 51,560 | 181.8 |
| 7X7Q | 102 | 710 | 5170 | 4,211 | 216 $Na^+$, 124 $Cl^-$ | — | 23,064 | 136.7 |
| mini-mini | 364 | 2635 | — | 25,924 | 1127 $Na^+$, 763 $Cl^-$ | — | 108,221 | 232.6 |

[a]From the topologies of replica 1 with ηθDNA 1.0. WT4, number of SIRAH coarse-grained water molecules, of four beads each. Bulk ions are the SIRAH $Na^+$, $K^+$, and $Cl^-$ beads; channel cations are the KW4 or NW4 types of Section 2.8 of the main text. [b]Edge of the truncated octahedron at the start of the simulation.

**Table S7.** Departure from the A Form and Arrival at the B Form in Each Replica of 116D[a]

| Replica | Length (μs) | Leaves A (ns) | Reaches B (ns) | RMSD to A (Å) | RMSD to B (Å) |
| --- | --- | --- | --- | --- | --- |
| *116D_015M (0.15 M NaCl)* | | | | | |
| 1 | 2 | 86 | no | 4.0 | 5.0 |
| 2 | 2 | 57 | 182 | 5.0 | 3.1 |
| 3 | 2 | 98 | 748 | 5.5 | 4.1 |
| 4 | 1 | 81 | no | 4.5 | 5.0 |
| 5 | 1 | no | no | 2.8 | 5.9 |
| 6 | 1 | 216 | 697 | 4.2 | 3.4 |
| *116D_3M (3 M NaCl)* | | | | | |
| 1 | 1 | no | no | 2.2 | 6.7 |
| 2 | 1 | 873[b] | no | 3.0 | 6.3 |
| 3 | 1 | no | no | 2.8 | 6.5 |
| 4 | 1 | 455[b] | no | 3.1 | 6.6 |
| 5 | 1 | no | no | 2.7 | 6.0 |
| 6 | 1 | 411[b] | no | 3.0 | 5.1 |

[a]Criteria in the text; "no", criterion not met within the simulated time. No replica that reached B returned to A. [b]At 3 M the RMSD to A crosses 3 Å late and only marginally (3.0–3.1 Å in 700–1000 ns), while the RMSD to B stays above 5 Å: this reflects the shortening and loss of pairs described in the main text, not a departure toward B.

**Table S8.** Nucleosome Core Particle (1KX5): Native SIRAH Simulation of Brandner et al. and the Two DNA Models under Our Protocol[a]

| Quantity | Brandner et al.[b] | Native SIRAH | ηθDNA 1.0 |
| --- | --- | --- | --- |
| RMSD of phosphates (Å) | 5.5–6.5 | 3.6 ± 0.2 | 3.8 ± 0.1 |
| RMSD of histones without tails (Å) | 5.1 (max 5.7) | 3.5 ± 0.2 | 4.0 ± 0.4 |
| DNA–histone interface without tails / crystal | ≈0.95 | 1.09 ± 0.02 | 1.14 ± 0.04 |
| Crystal Arg contacts kept (%) | >80[c] | 82 ± 6 | 90 ± 2 |
| Crystal Lys contacts kept (%) | >80[c] | 89 ± 5 | 92 ± 6 |
| Arg + Lys in contact / crystal | — | 1.12 ± 0.08 | 1.28 ± 0.06 |
| Minor-groove Arg/Lys of the crystal (27) with occupancy > 60% | 19 | 21.3 ± 1.2 | 21.7 ± 0.6 |
| Minor-groove Arg/Lys of the crystal with occupancy < 10% | 4[d] | 4.3 ± 0.6 | 4.0 ± 1.0 |
| Base pairs with occupied minor groove in the crystal (63) still occupied > 60% | — | 55.7 ± 1.2 | 54.3 ± 2.9 |

[a]Mean ± standard deviation over three 1 μs replicas per model, 700–1000 ns for time averages and 0–1000 ns for occupancies. Definitions in the text. [b]One 5 μs simulation with the native SIRAH DNA model, GROMACS, as reported in ref 2; their contact and minor-groove counts use similar but not identical criteria. [c]Arginines and lysines together (2 of 22 contacts lost on average). [d]Anchoring sites lost, reported as base pairs 40, 48, 104, and 133.

**Table S9.** Effect of Three Additional Replicas (0–1000 ns)[a]

| Observable | Replicas 1–3 | Replicas 4, 5, 6 | All six | New replicas outside the range of 1–3 |
| --- | --- | --- | --- | --- |
| *116D_015M (replicas 4–6 added)* | | | | |
| Core RMSD (Å) | 3.2 ± 0.5 | 3.4, 2.1, 2.6 | 2.9 ± 0.5 | 5 (2.1), 6 (2.6) |
| η/θ in basins (%) | 97.3 ± 3.1 | 89.8, 98.1, 98.9 | 96.4 ± 3.8 | 4 (89.8) |
| φ/χ in basins (%) | 97.9 ± 1.5 | 97.3, 98.1, 99.7 | 98.1 ± 1.2 | 6 (99.7) |
| Native pairs (%) | 69.9 ± 10.3 | 50.5, 69.6, 83.0 | 68.8 ± 12.3 | 4 (50.5), 6 (83.0) |
| *116D_3M (replicas 4–6 added)* | | | | |
| Core RMSD (Å) | 2.5 ± 0.1 | 2.5, 2.7, 2.5 | 2.6 ± 0.1 | 5 (2.7) |
| η/θ in basins (%) | 85.1 ± 5.7 | 91.6, 90.7, 95.2 | 88.8 ± 5.6 | 4 (91.6), 5 (90.7), 6 (95.2) |
| φ/χ in basins (%) | 98.1 ± 0.9 | 97.8, 98.5, 99.6 | 98.4 ± 0.9 | 6 (99.6) |
| Native pairs (%) | 57.5 ± 9.6 | 72.9, 62.4, 46.0 | 58.9 ± 10.6 | 4 (72.9), 6 (46.0) |
| *1M6G (replicas 4–6 added)* | | | | |
| Core RMSD (Å) | 3.7 ± 0.5 | 3.3, 3.7, 4.7 | 3.8 ± 0.6 | 4 (3.3), 6 (4.7) |
| η/θ in basins (%) | 72.4 ± 0.7 | 69.1, 70.9, 68.4 | 70.9 ± 1.9 | 4 (69.1), 5 (70.9), 6 (68.4) |
| φ/χ in basins (%) | 98.8 ± 1.3 | 98.8, 99.0, 94.2 | 98.0 ± 2.0 | 6 (94.2) |
| Native pairs (%) | 71.8 ± 4.5 | 80.3, 63.2, 67.5 | 71.1 ± 6.4 | 4 (80.3), 5 (63.2) |
| *8Y0F (replicas 4–6 added)* | | | | |
| Core RMSD (Å) | 4.3 ± 0.6 | 4.3, 4.6, 4.8 | 4.4 ± 0.5 | none |
| η/θ in basins (%) | 56.3 ± 4.6 | 64.1, 61.0, 63.1 | 59.5 ± 4.7 | 4 (64.1), 5 (61.0), 6 (63.1) |
| φ/χ in basins (%) | 88.8 ± 5.0 | 90.3, 86.5, 94.1 | 89.6 ± 4.1 | none |
| Native pairs (%) | 28.2 ± 15.9 | 31.8, 39.7, 37.2 | 32.2 ± 11.3 | 5 (39.7) |
| *6ZTE (replicas 4–6 added)* | | | | |
| Core RMSD (Å) | 4.0 ± 0.6 | 3.7, 4.1, 4.7 | 4.1 ± 0.5 | none |
| η/θ in basins (%) | 85.9 ± 0.8 | 85.8, 87.8, 77.5 | 84.8 ± 3.7 | 5 (87.8), 6 (77.5) |
| φ/χ in basins (%) | 93.6 ± 1.7 | 92.4, 92.8, 92.5 | 93.1 ± 1.2 | none |
| Native pairs (%) | 53.7 ± 18.8 | 56.2, 57.2, 59.6 | 55.7 ± 12.1 | none |
| G·G pairs (%) | 54.8 ± 6.5 | 73.5, 66.1, 30.4 | 55.7 ± 15.2 | 4 (73.5), 5 (66.1), 6 (30.4) |
| Tetrad RMSD (Å) | 2.1 ± 0.0 | 2.4, 2.1, 2.3 | 2.2 ± 0.1 | 4 (2.4), 6 (2.3) |
| Channel cations | 2.0 ± 0.0 | 2.0, 2.0, 2.0 | 2.0 ± 0.0 | none |
| *1JPQ (replicas 4–6 added)* | | | | |
| Core RMSD (Å) | 3.6 ± 0.5 | 2.9, 3.6, 3.3 | 3.4 ± 0.4 | 4 (2.9) |
| η/θ in basins (%) | 71.7 ± 1.2 | 68.4, 77.5, 77.4 | 73.1 ± 3.7 | 4 (68.4), 5 (77.5), 6 (77.4) |
| φ/χ in basins (%) | 67.2 ± 1.4 | 66.5, 71.2, 74.5 | 69.0 ± 3.3 | 5 (71.2), 6 (74.5) |
| G·G pairs (%) | 59.3 ± 6.5 | 61.9, 63.0, 61.9 | 60.8 ± 4.5 | none |
| Tetrad RMSD (Å) | 2.5 ± 0.0 | 2.3, 2.2, 2.4 | 2.4 ± 0.1 | 4 (2.3), 5 (2.2) |
| Channel cations | 2.4 ± 0.5 | 3.0, 2.1, 3.0 | 2.6 ± 0.5 | none |
| *1JPQ_KCl (replicas 4–6 added)* | | | | |
| Core RMSD (Å) | 3.4 ± 0.5 | 3.1, 3.6, 3.5 | 3.4 ± 0.3 | none |
| η/θ in basins (%) | 73.2 ± 3.7 | 70.3, 73.6, 70.1 | 72.3 ± 2.8 | none |
| φ/χ in basins (%) | 73.1 ± 3.9 | 69.0, 71.2, 68.5 | 71.3 ± 3.3 | 4 (69.0), 6 (68.5) |
| G·G pairs (%) | 68.2 ± 7.5 | 61.7, 62.3, 43.6 | 62.1 ± 10.7 | 6 (43.6) |
| Tetrad RMSD (Å) | 2.6 ± 0.6 | 2.1, 2.4, 2.1 | 2.4 ± 0.4 | none |
| Channel cations | 2.7 ± 0.5 | 2.4, 3.0, 3.0 | 2.7 ± 0.4 | none |
| *7LL0_k_KCl (replicas 4–6 added)* | | | | |
| Core RMSD (Å) | 2.8 ± 0.4 | 2.8, 3.1, 3.2 | 2.9 ± 0.3 | none |
| η/θ in basins (%) | 66.8 ± 4.9 | 72.6, 59.7, 65.7 | 66.4 ± 5.1 | 4 (72.6), 5 (59.7) |
| φ/χ in basins (%) | 94.9 ± 1.2 | 93.6, 95.4, 96.4 | 95.0 ± 1.1 | 6 (96.4) |
| G·G pairs (%) | 56.9 ± 2.3 | 53.0, 61.1, 59.2 | 57.3 ± 3.1 | 4 (53.0), 5 (61.1) |
| Tetrad RMSD (Å) | 1.5 ± 0.1 | 1.8, 1.4, 1.4 | 1.5 ± 0.2 | 4 (1.8) |
| Channel cations | 3.0 ± 0.0 | 3.0, 3.0, 3.0 | 3.0 ± 0.0 | none |
| *352D (replicas 4–6 added)* | | | | |
| Core RMSD (Å) | 1.7 ± 0.2 | 1.5, 1.7, 1.9 | 1.7 ± 0.1 | 6 (1.9) |
| η/θ in basins (%) | 71.5 ± 5.0 | 66.8, 65.1, 71.1 | 69.6 ± 4.3 | 5 (65.1) |
| φ/χ in basins (%) | 97.9 ± 3.4 | 99.2, 99.7, 99.9 | 98.7 ± 2.4 | none |
| G·G pairs (%) | 38.2 ± 2.5 | 42.5, 39.6, 40.0 | 39.5 ± 2.3 | 4 (42.5) |
| Tetrad RMSD (Å) | 1.7 ± 0.2 | 1.5, 1.7, 1.9 | 1.7 ± 0.1 | 6 (1.9) |
| Channel cations | 3.0 ± 0.1 | 3.1, 3.0, 3.0 | 3.0 ± 0.1 | none |

[a]Mean ± standard deviation over replicas; for replicas 4–6, the value of each. Range of replicas 1–3: from the minimum to the maximum of the three. Native pairs: percentage of frames with all native hydrogen-bond contacts of a pair within 4.5 Å, excluding terminal pairs (Watson–Crick pairs; in 6ZTE, the duplex part). Observables as in Table 3 of the main text.

**Table S10.** Extension of Replicas 1–3 to 2 μs[a]

| Observable | 0–1 μs, replicas 1, 2, 3 | 1–2 μs, replicas 1, 2, 3 | Mean, 0–1 → 1–2 μs |
| --- | --- | --- | --- |
| *116D_015M* | | | |
| Core RMSD (Å) | 2.7, 3.6, 3.2 | 3.0, 3.9, 5.3 | 3.2 → 4.1 |
| $\eta/\theta$ in basins (%) | 99.0, 93.7, 99.1 | 98.6, 96.4, 98.9 | 97.3 → 98.0 |
| $\varphi/\chi$ in basins (%) | 97.7, 96.5, 99.4 | 99.2, 97.9, 99.2 | 97.9 → 98.8 |
| Native pairs (%) | 69.3, 80.5, 59.9 | 64.3, 76.8, 79.8 | 69.9 → 73.7 |
| *1JVE* | | | |
| Core RMSD (Å) | 2.4, 2.5, 2.2 | 2.5, 3.4, 2.1 | 2.4 → 2.7 |
| $\eta/\theta$ in basins (%) | 93.6, 92.2, 95.0 | 93.8, 91.4, 94.9 | 93.6 → 93.4 |
| $\varphi/\chi$ in basins (%) | 97.8, 99.0, 99.7 | 97.7, 98.4, 98.5 | 98.8 → 98.2 |
| Native pairs (%) | 83.3, 78.9, 86.4 | 77.3, 55.0, 77.0 | 82.9 → 69.8 |
| *7LL0_k* | | | |
| Core RMSD (Å) | 2.6, 2.6, 2.2 | 2.7, 3.1, 3.4 | 2.4 → 3.1 |
| $\eta/\theta$ in basins (%) | 65.4, 66.4, 68.1 | 65.0, 68.2, 70.0 | 66.6 → 67.7 |
| $\varphi/\chi$ in basins (%) | 96.0, 94.3, 93.5 | 95.6, 93.0, 94.5 | 94.6 → 94.4 |
| G·G pairs (%) | 58.6, 57.1, 56.9 | 58.2, 56.3, 51.8 | 57.5 → 55.4 |
| Tetrad RMSD (Å) | 1.5, 1.5, 1.5 | 1.4, 1.5, 2.0 | 1.5 → 1.6 |
| Channel cations | 3.0, 3.0, 3.0 | 3.0, 3.0, 3.0 | 3.0 → 3.0 |
| *3QBA_x3_nodis* | | | |
| Core RMSD (Å) | 2.7, 3.1, 2.8 | 3.4, 3.4, 3.4 | 2.9 → 3.4 |
| $\eta/\theta$ in basins (%) | 82.3, 89.1, 84.9 | 80.3, 89.4, 83.0 | 85.4 → 84.2 |
| $\varphi/\chi$ in basins (%) | 68.4, 71.8, 71.7 | 67.2, 70.4, 68.4 | 70.6 → 68.6 |
| Native pairs (%) | 67.5, 73.0, 74.3 | 60.7, 75.4, 65.4 | 71.6 → 67.1 |

[a] Averages over each half of the 2 μs trajectories. Observables as in Table S9.

**Table S11.** Axial Extension and Radius of the Phosphates in Z-DNA (700–1000 ns)[a]

| System | Model | Extension, input (Å) | Extension, simulated (Å) | Ratio | Radius, input (Å) | Radius, simulated (Å) |
| --- | --- | --- | --- | --- | --- | --- |
| 4OCB | ηθDNA | 41.3 | 49.2 ± 1.1 | 1.19 ± 0.03 | 6.7 | 6.2 ± 0.2 |
| 3QBA | ηθDNA | 21.2 | 24.4 ± 2.2 | 1.15 ± 0.10 | 6.2 | 4.8 ± 0.1 |
| 3QBA_015M | ηθDNA | 21.2 | 26.2 ± 0.8 | 1.23 ± 0.04 | 6.2 | 5.0 ± 0.2 |
| 3QBA_x3 | ηθDNA | 63.7 | 67.9 ± 0.2 | 1.07 ± 0.00 | 6.9 | 6.2 ± 0.1 |
| 3QBA_x3_nodis | ηθDNA | 63.7 | 67.1 ± 2.2 | 1.05 ± 0.03 | 6.9 | 6.2 ± 0.2 |
| 3WBO_x3 | ηθDNA | 63.9 | 68.1 ± 1.1 | 1.07 ± 0.02 | 7.0 | 6.3 ± 0.1 |
| 181D_x3 | ηθDNA | 63.5 | 69.6 ± 0.9 | 1.10 ± 0.01 | 6.9 | 6.3 ± 0.3 |
| 2F8W_x3 | ηθDNA | 62.8 | 65.3 ± 2.0 | 1.04 ± 0.03 | 6.7 | 6.2 ± 0.2 |
| 4OCB | native SIRAH | 41.4 | 37.5 ± 2.0 | 0.91 ± 0.05 | 6.7 | 7.3 ± 0.5 |
| 1BNA | ηθDNA | 36.4 | 35.7 ± 0.3 | 0.98 ± 0.01 | 9.0 | 8.8 ± 0.0 |
| 1BNA | native SIRAH | 36.3 | 36.3 ± 0.2 | 1.00 ± 0.01 | 9.0 | 9.0 ± 0.0 |

[a]Extension: span of the phosphate beads projected on the helical axis. Ratio: simulated over input. Mean ± standard deviation over three replicas. The input structures of the two models differ slightly because they are mapped to different beads.

**Table S12.** Production Speed (μs/day)[a]

| System | Beads | ηθDNA, GPU 1 | ηθDNA, GPU 2 | ηθDNA, GPU 3 | Native SIRAH (GPU) |
|---|---|---|---|---|---|
| 1BNA | 4,320 | 13.0 | 13.2 | 12.8 | 11.7 (1) |
| 116D_015M | 4,300 | 12.6 | 13.1 | 12.7 | 11.8 (2), 10.9 (3) |
| 116D_3M | 2,746 | 13.0 | 13.5 | 13.1 | 11.9 (1) |
| 1JVE | 4,708 | 10.0 | 10.7 | 9.6 | 11.7 (1) |
| 1NQS | 4,784 | 10.3 | 10.6 | 9.5 | 10.9 (3) |
| 1M6G | 4,870 | 10.3 | 10.0 | 10.0 | — |
| 8Y0F | 7,039 | 10.9 | 10.9 | 9.8 | — |
| 4OCB | 3,126 | 13.3 | 13.1 | 13.0 | 11.1 (3) |
| 3QBA | 1,486 | 15.9 | 15.2 | — | — |
| 3QBA_015M | 2,338 | — | 15.1 | — | — |
| 3QBA_x3 | 5,092 | 11.6 | — | — | — |
| 3QBA_x3_nodis | 5,092 | 11.1 | 11.6 | 10.8 | — |
| 181D_x3 | 5,089 | 11.5 | 11.5 | 10.3 | — |
| 3WBO_x3 | 5,090 | 11.5 | 11.1 | 10.8 | — |
| 2F8W_x3 | 5,088 | 11.4 | 11.4 | 10.2 | — |
| 7LL0_k | 3,526 | 12.3 | 12.9 | 12.5 | — |
| 7LL0_k_KCl | 3,526 | 12.8 | 12.8 | 11.9 | — |
| 1JPQ | 2,468 | 11.7 | 11.8 | 11.4 | — |
| 1JPQ_KCl | 2,468 | 11.9 | 11.7 | 11.6 | — |
| 352D | 3,586 | 12.6 | 13.2 | 12.7 | 11.3 (1) |
| 6ZTE | 6,025 | 11.0 | 10.9 | 10.1 | — |
| 1KX5 | 51,560 | 4.2 | 4.2 | — | 3.8 (1), 3.9 (2) |
| 7X7Q | 23,064 | — | 6.8 | 5.8 | 6.4 (2), 5.3 (3) |
| mini-mini | 108,221 | 1.6 | 1.6 | 1.1 | — |

[a]Median over the 100 ns production chunks of all replicas run on each GPU. —, not run on that GPU. Native SIRAH systems have nearly the same number of beads as with ηθDNA. The native 352D replicas run on GPU 2 are omitted because two of them shared the GPU.

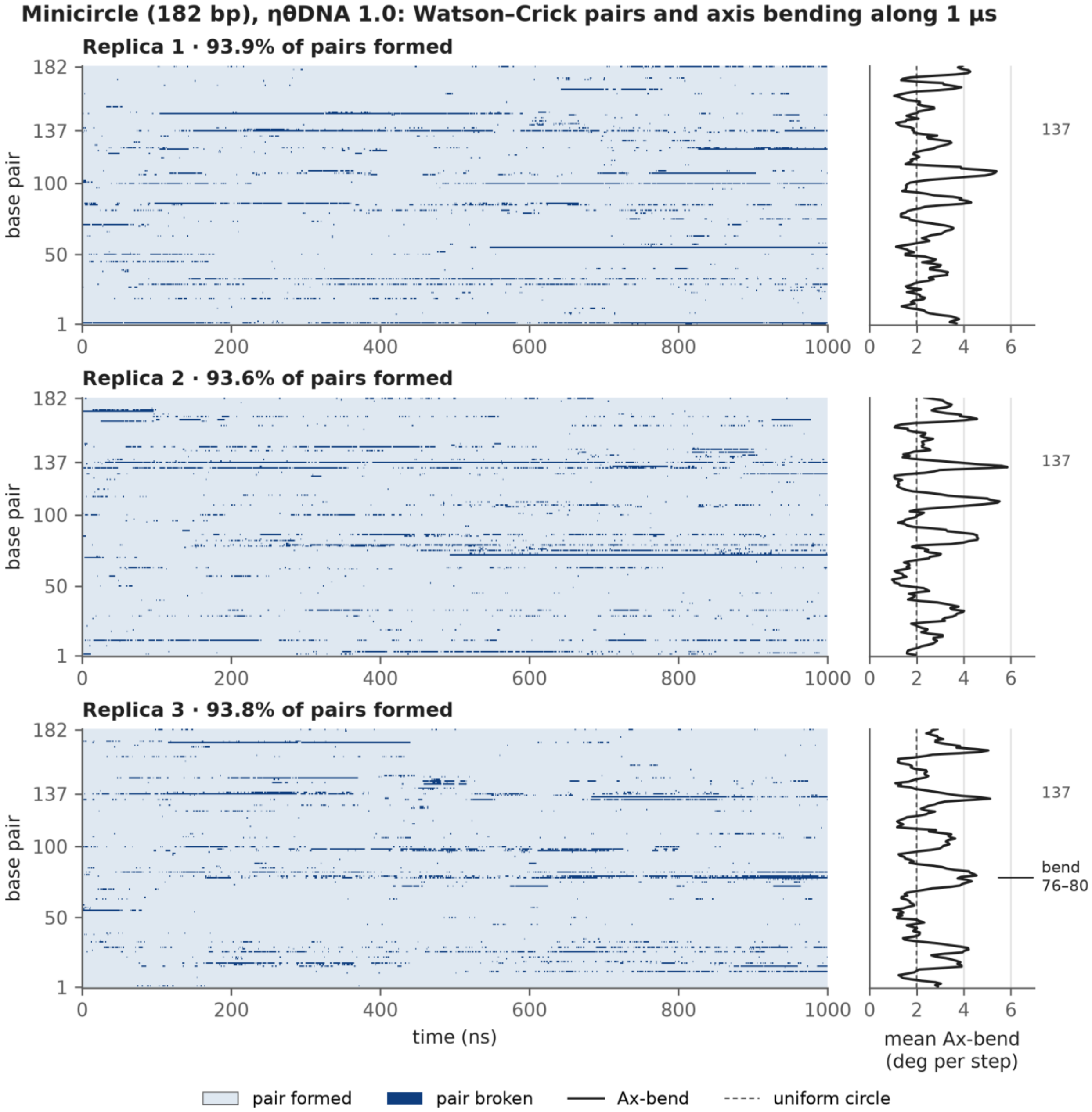


**Figure S1.** Watson–Crick pairs and axis bending of the minicircle (182 bp) with ηθDNA 1.0 along 1 μs, three replicas. Left: each column is 1 ns; a pair is shown as broken when it is not formed in more than half of the frames of that nanosecond (a pair is formed when all its hydrogen-bond contacts are within 4.5 Å, as in Table 3 of the main text). Base pairs are numbered along strand 1. Right: mean Ax-bend per step over 0–1000 ns (Curves+, one frame per ns; dashed line, uniform circle, 360°/182). Pair 137 and the bent region of replica 3 (pairs 76–80) are marked.

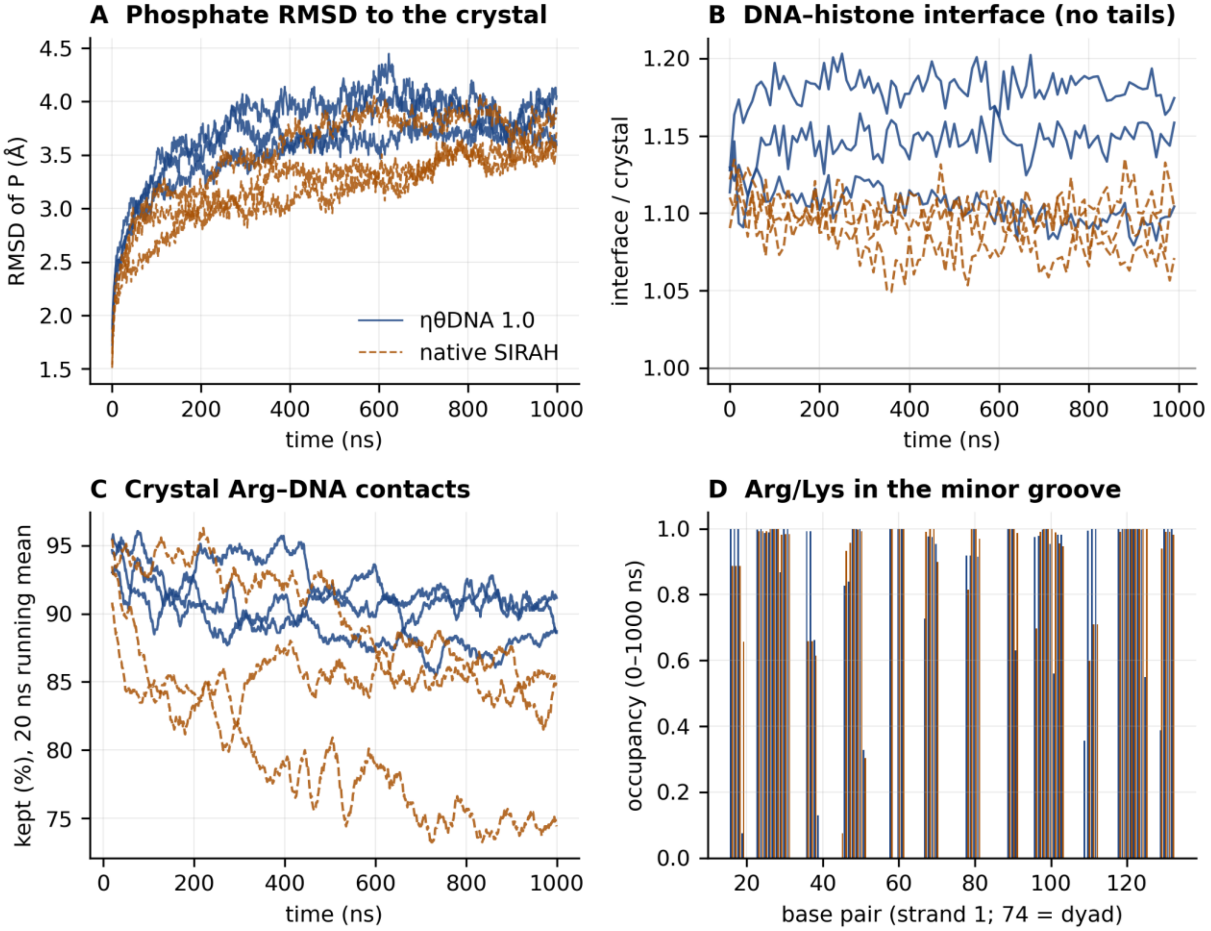


**Figure S2.** Nucleosome core particle (1KX5) with ηθDNA 1.0 (blue, solid) and the native SIRAH DNA model (orange, dashed), three 1 μs replicas each. (A) RMSD of the phosphate beads to the crystal structure. (B) DNA–histone interface without tails, normalized to the crystal. (C) Fraction of the crystal arginine–DNA contacts present (20 ns running mean). (D) Occupancy of the minor groove by arginines and lysines for the base pairs whose minor groove is occupied in the crystal (mean of three replicas).

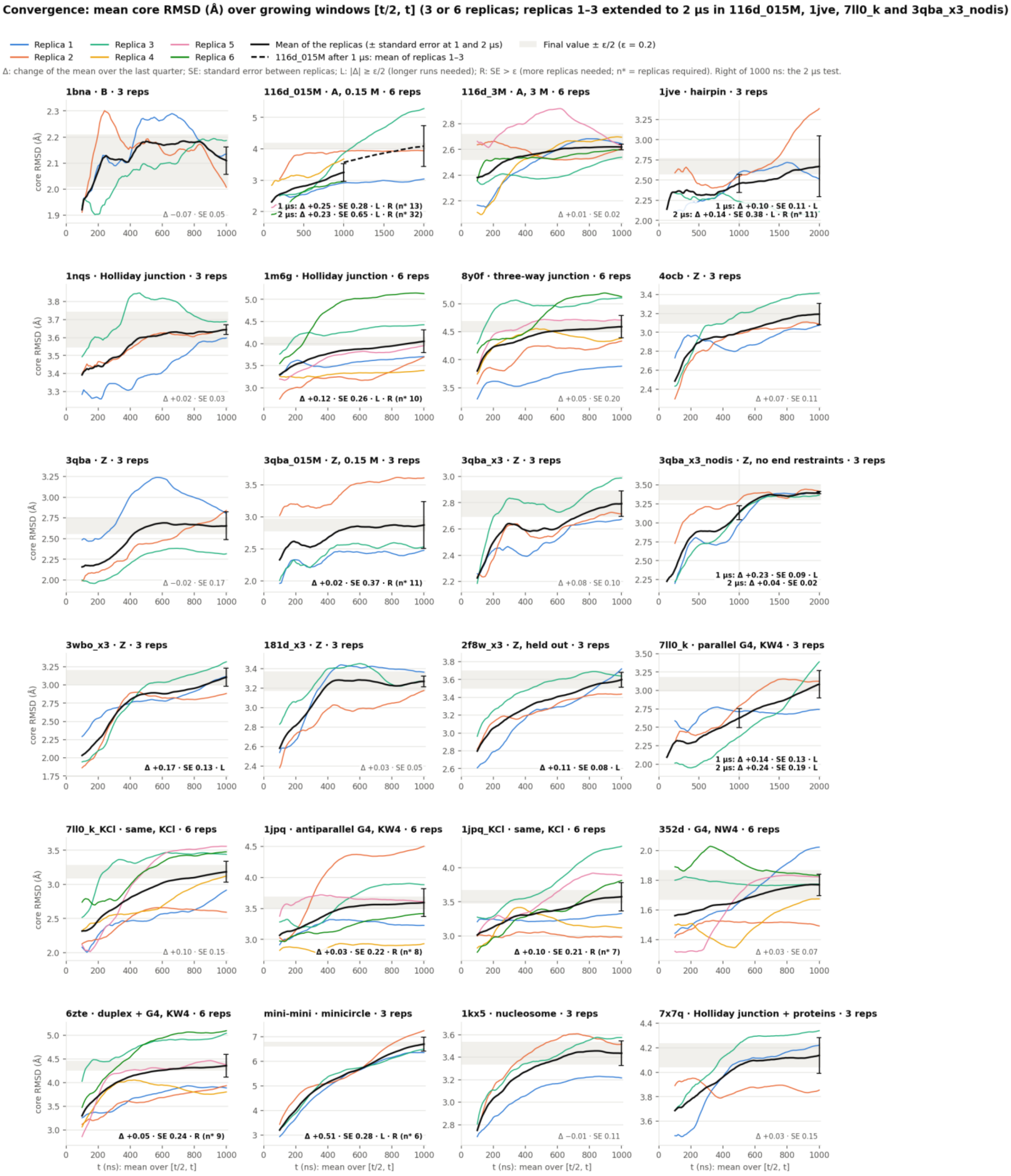


**Figure S3.** Convergence of the core RMSD for the 24 systems. Colored lines, replicas; black line, mean of the replicas with its standard error at 1 and 2 μs; shaded band, final value ± ε/2 (ε = 0.2 Å). Δ, change of the mean in the last quarter; SE, standard error between replicas. In 116D_015M, 1JVE, 7LL0_k, and 3QBA_x3_nodis, replicas 1–3 were extended to 2 μs (right of 1000 ns).

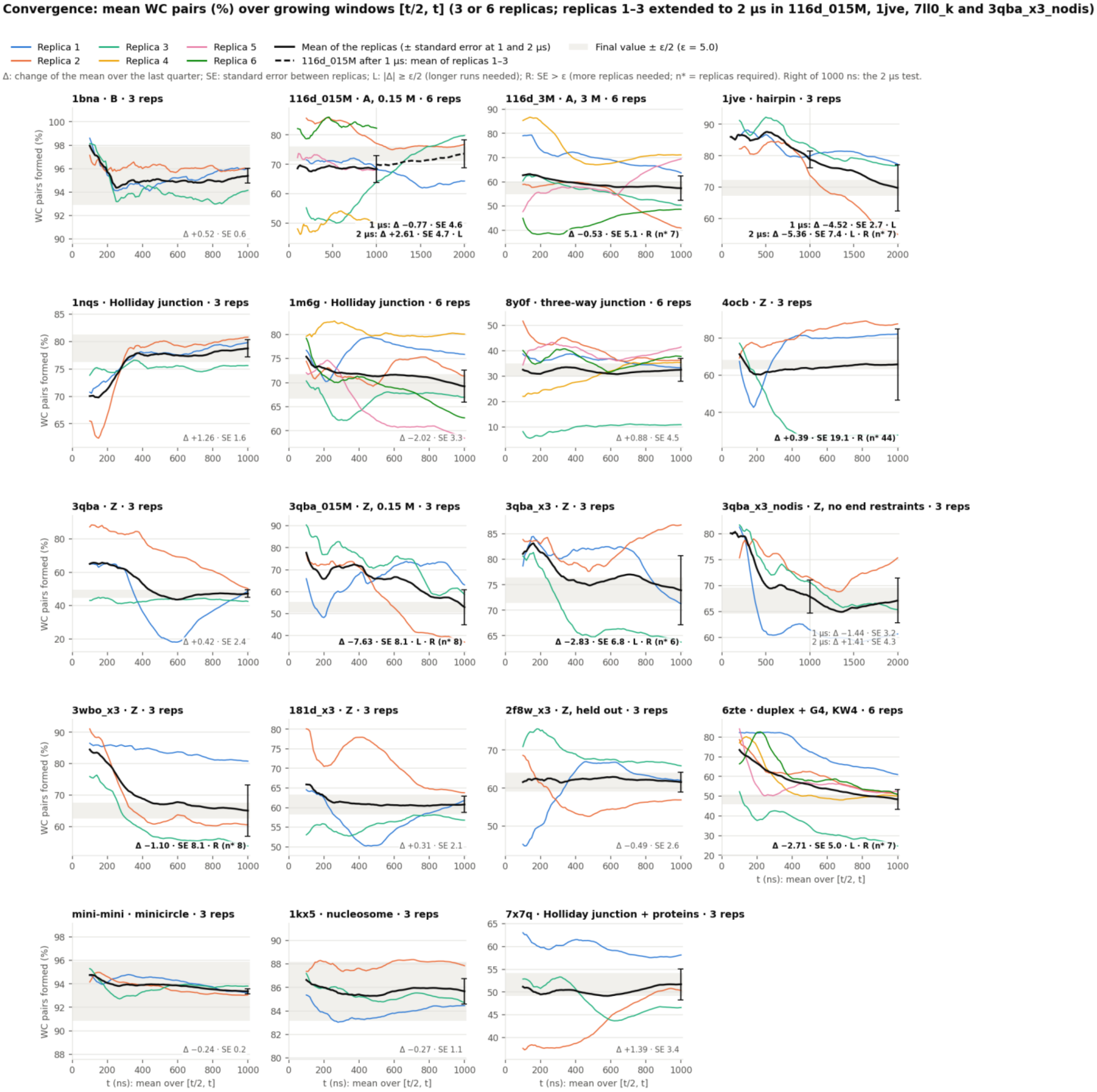



**Figure S4.** Convergence of the fraction of native base pairs formed (Watson–Crick pairs; G·G Hoogsteen pairs of the tetrads in G-quadruplexes), as in Figure S3, with $\varepsilon = 5$ percentage points.
